# Transcription factor 4 coordinates striatal progenitor maintenance and medium spiny neuron specification

**DOI:** 10.64898/2026.11.30.770338

**Authors:** Nathaniel J. Robinson, Lucas M. James, Jennifer J. Tuscher, Lara Ianov, Benjamin D. Philpot, Jeremy J. Day

## Abstract

The striatum plays critical roles in motor coordination, executive function, and reward learning. At the molecular level, striatal neurogenesis is governed by spatiotemporally precise gene expression programs that are orchestrated by master transcription factors (TFs) operating within defined progenitor populations. Notably, a host of neurodevelopmental disorders (NDDs) are associated with mutations in these TFs and are characterized by motor, cognitive, and reward-related behavioral dysfunction, thus implicating the striatum in their pathophysiology. However, the extent to which striatal neurodevelopment is impaired in these disorders remains poorly understood. By integrating gene expression profiling of an NDD mouse model with single-cell transcriptomics spanning neurotypical development in rodents and humans, we have uncovered a previously unknown function for the NDD-associated TF, transcription factor 4 (TCF4), in regulating pluripotency and neuronal specification in the developing striatum. Mechanistically, we found TCF4 choreographs parallel transcriptional networks that balance progenitor self-renewal with differentiation into medium spiny neurons (MSNs), the primary output neurons of the striatum. In line with this, TCF4 genetic depletion aberrantly enhanced progenitor expansion and dramatically skewed the distributions of molecularly, spatially, and functionally distinct MSN subtypes *in vitro* and *in vivo*. These alterations were mirrored in progenitors and neurons generated from patient-derived induced pluripotent stem cells (iPSCs) using an innovative differentiation protocol and were ameliorated by CRISPR/Cas9-mediated base editing. Our results reveal TCF4 as a key regulator of striatal progenitor dynamics and MSN specification. These findings expand our fundamental understanding of striatal development and provide a rationale for examining transcriptional dysfunction in the striatum as a driver of neurodevelopmental pathology.

## INTRODUCTION

Neurodevelopmental disorders (NDDs) comprise a broad spectrum of conditions in which altered brain development *in utero* and during early childhood leads to delayed or absent neurocognitive milestones. NDDs are broadly classified as autism spectrum disorders (ASD), intellectual disabilities (ID), attention-deficit/hyperactivity disorders (ADHD), and other motor, communication, and learning disorders^1^. In addition, genetic and neurologic evidence indicates that these “canonical” NDDs exist on a developmental continuum with other neuropsychiatric disorders, such as schizophrenia (SCZ) and bipolar disorder (BPD), in which critical periods of brain development are disrupted^2^. Etiologically, NDDs encompass both rare Mendelian syndromes and common neuropsychiatric diseases characterized by polygenicity and high genetic and phenotypic heterogeneity^3,4^. In spite of this variability, NDDs show considerable overlap in their neurobehavioral spectra, suggesting shared underlying mechanisms operating within conserved neural pathways. However, the identities and spatiotemporal features of these mechanisms within the developing brain remain incompletely understood.

The striatum, a central component of the basal ganglia, integrates projections across a distributed network of cortical, subcortical, and brainstem structures. As the hub of this network, the striatum oversees neurocognitive domains related to motor coordination^5^, executive functioning^6^, language processing^7^, and social reward learning^8^, all of which are disrupted across a spectrum of NDDs. The principal neural substrates for coordinating these processes in the striatum are medium spiny neurons (MSNs), GABAergic projection neurons that are categorized into two subtypes based on their expression of D1 or D2 dopamine receptors (D1-MSNs and D2-MSNs, respectively). In turn, D1- and D2-MSNs make unique contributions to striatally-mediated behaviors through their divergent responses to dopamine (DA)^9^. The striatum can be further divided into spatially and neurochemically defined compartments, termed the striosome and matrix, that relay distinct sets of inputs and outputs^10^ and exhibit characteristic patterns of DA transmission^11^. Developmentally, MSN subtype specification and striosome-matrix compartmentalization arise through a complex differentiation cascade involving two intermediate progenitor (IP) pools, termed apical (AP) and basal progenitors (BP), in the lateral ganglionic eminence (LGE)^12,13^. Although the striosome and matrix each harbor D1- and D2-MSNs^14,15^, they emerge from separate AP and BP subpopulations during discrete developmental windows^16^. However, despite the presence of MSN subtype^17^ and striosome-matrix^18^ imbalances in a number of NDD models, the mechanistic links between MSN specification and NDD pathophysiology are not well understood.

At the molecular level, many NDDs are characterized by widespread transcriptomic and epigenomic dysregulation^19,20^. This frequently arises due to genetic variants affecting the expression or function of master regulatory transcription factors (TFs) in the developing brain^4^. These TFs operate pleiotropically to coordinate development across brain regions, enabling functional specialization while simultaneously guiding integration into neural circuits^21,22^. Transcription factor 4 (TCF4), a member of the basic helix-loop-helix (bHLH) TF family, serves as a prototypical example of such an NDD-associated master regulator. Rare loss-of-function (LOF) variants in *TCF4* cause the Mendelian NDD Pitt-Hopkins syndrome (PTHS)^23–25^, an ASD-related condition that is characterized by ID, language impairment, motor incoordination, and executive and social deficits^26^. Moreover, common *TCF4* variants have been associated with SCZ^27^, BPD^28^, and non-syndromic ASD^29^ and ID^30^, whose shared clinical features have been tied to striatal dysfunction^31,32^. However, although TCF4-driven transcriptional programs have been probed for their neurodevelopmental and neurophysiological functions^33–35^, such efforts have been limited to a handful of brain regions, notably excluding the striatum, and have often lacked developmentally requisite temporal resolution.

In this study, we sought to overcome these limitations by exploring the relationship between TCF4 function and striatal cell type specification. Leveraging single-cell and bulk transcriptomics paired with molecular and functional assays of striatal neurodevelopment, we identified subpopulations of striatal BPs in which TCF4 is preferentially active, and we linked changes in TCF4 function to deficient differentiation of these progenitors into D1-MSNs. Importantly, we demonstrated that these effects are conserved between a PTHS animal model and multiple human-derived models of MSN neurogenesis and are recapitulated by both CRISPR interference-mediated reduction and a PTHS-associated LOF mutation.

## RESULTS

### TCF4 exhibits cell type- and temporally-specific expression patterns in the developing striatum

TCF4 acts as an essential regulator of neural progenitor survival, self-renewal, and differentiation into distinct neuron types across multiple brain regions^36–38^. Previous studies cataloging region-specific TCF4 expression noted lower expression in the striatum compared to cortex and hippocampus that was largely limited to macroglia and GABAergic interneurons^39,40^. Importantly, however, they also revealed conserved expression patterns in the LGE and medial ganglionic eminence (MGE)^41^, which produces striatal interneurons, suggesting a role for TCF4 in regulating striatal neurogenesis. To address this, we first sought to map the distribution of *Tcf4* expression in the developing striatum by leveraging publicly available RNA *in situ* hybridization and single-nucleus RNA sequencing (snRNAseq) data. In mice, *Tcf4* exhibited well-defined expression patterns in the LGE and MGE throughout *in utero* striatal neurogenesis (**Fig. 1a**). Notably, *Tcf4* expression appeared spatially restricted to the ventricular zone (VZ), where APs are maintained, and subventricular zone (SVZ), where BPs reside and newborn neurons are established, and was greatest during the peak period of neurogenesis (E11.5-E15.5). These patterns were paralleled by the expression of *Gsx2*, which marks LGE neural progenitor cells (NPCs), as well as *Ascl1*, which marks APs and BPs, and *Dlx1*/*Dlx2*, which mark BPs^16^. In line with this, snRNAseq of the mouse striatum across embryonic and postnatal development^42^ revealed that *Tcf4* was highly and selectively expressed in BP-like cells marked by *Ascl1* and *Dlx2* (**Fig. 1b-c** and **Table S1**). *Tcf4* expression was also markedly elevated in so-called “neural progenitors” that are enriched for markers of LGE (*Meis2*) (**Fig. 1c**) and MGE (*Erbb4*) cells as well as those derived from the caudal ganglionic eminence (CGE; *Adarb2*) (**Table S1**)^43–45^. This population may thus represent a mixture of multipotent MSN and interneuron precursors, consistent with previous observations implicating TCF4 in interneuron differentiation and maturation^33,46^.

**Figure 1.**
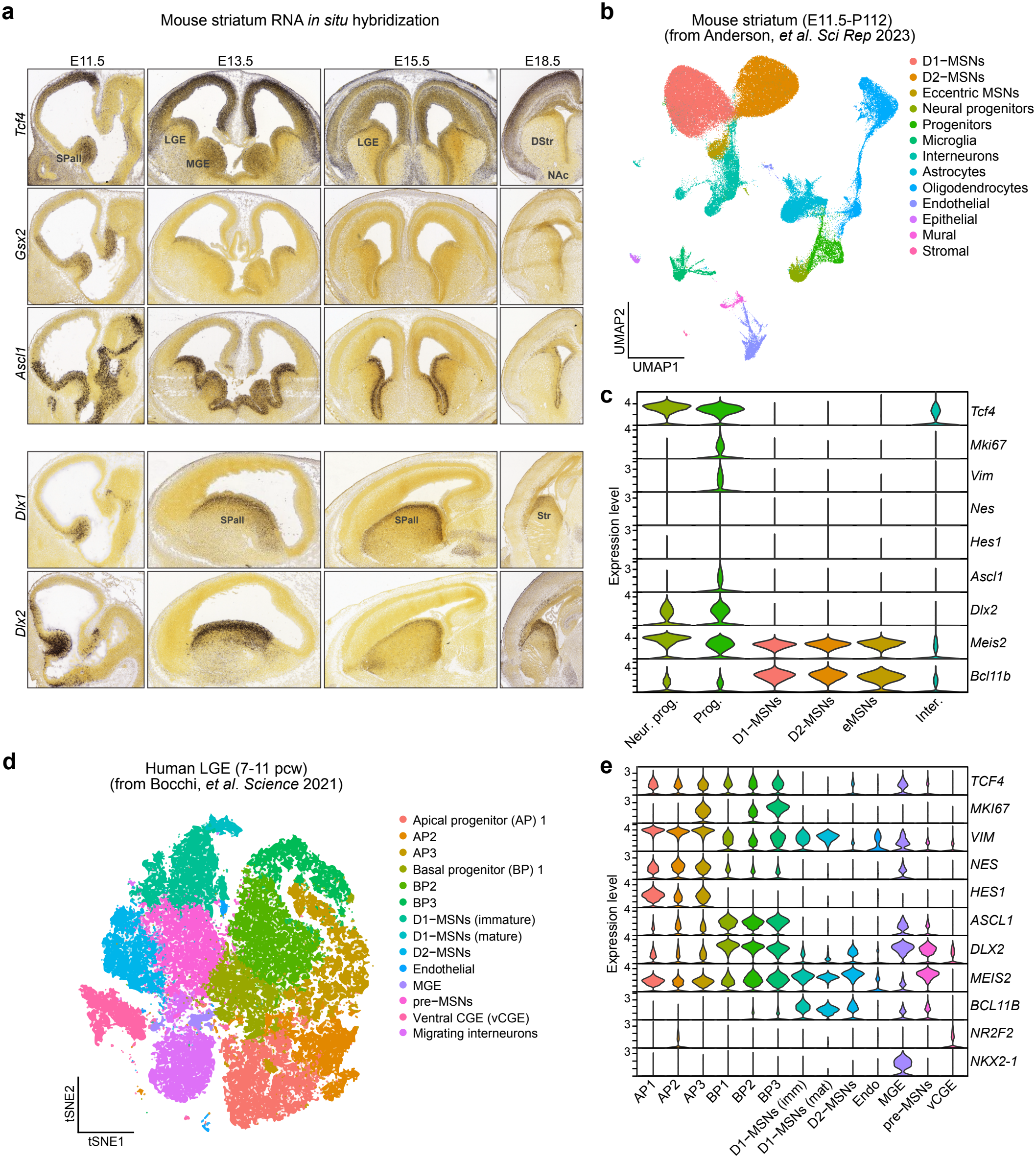
TCF4 exhibits cell type- and temporally-specific expression patterns in the developing striatum. **a**, RNA *in situ* hybridization on coronal (top) and sagittal (bottom) brain sections showing expression of *Tcf4* in the mouse ganglionic eminences and striatum at the indicated time points during embryogenesis. *Tcf4* is expressed in the VZ of the subpallium (SPall), which ultimately gives rise to the striatum (DStr: dorsal striatum; NAc: nucleus accumbens). At E13.5, the MGE and LGE emerge, where *Tcf4* is expressed in the VZ and SVZ. Expression is maintained in these regions at diminishing levels until late embryogenesis (E18.5). Throughout this period, the spatial distribution of *Tcf4* expression overlaps with markers of intermediate progenitors (*Gsx2, Ascl1, Dlx1/2*) that give rise to striatal neurons. Images taken from the Allen Developing Mouse Brain Atlas. **b**, Uniform manifold approximation and projection (UMAP) embedding generated from integrated snRNAseq of the mouse striatum across *in utero* development and the postnatal lifespan. **c**, Violin plot showing expression of *Tcf4*, the proliferation marker *Mki67*, and markers of stem and progenitor populations in the mouse striatum shown in (b). Expression is shown for all progenitor and neuronal populations. **d**, *t*-distributed stochastic neighbor embedding (tSNE) embedding of snRNAseq data from the human LGE at 7-11 weeks post-conception (pcw). Samples contained LGE-resident neuronal and progenitor populations as well as transiently migrating interneurons and residual cells from other GEs, which were retained for visualization. **e**, Violin plot showing expression of *TCF4*, the proliferation marker *MKI67*, and markers of stem and progenitor populations in the human LGE shown in (d). Expression is shown for all LGE-intrinsic cell types. CGE and MGE are included for comparison and to show specificity of the CGE- and MGE-specific markers *NR2F2* and *NKX2-1*, respectively.

Given that APs and BPs inhabit spatiotemporally and developmentally discrete niches in the LGE^16^, we next wanted to quantify *TCF4* expression in individual AP and BP pools. To do so, we utilized a snRNAseq dataset from human LGE tissue collected between 7-11 weeks post-conception^47^. This analysis identified three molecularly distinct subtypes each of APs and BPs, as well as immature “pre-MSNs” that give rise to both D1- and D2-MSNs (**Fig. 1d**). These IP populations were well-conserved with progenitors in the developing mouse striatum, particularly BPs (Fig. S1a). *TCF4* was robustly expressed across all IP subpopulations, with the highest expression in *ASCL1*^+^/*DLX2*^+^ BPs (**Fig. 1e**). Indeed, *TCF4* expression levels in LGE IPs were comparable to MGE-derived cells (**Fig. 1e**), where TCF4 is known to play a role in regulating interneuron specification. Similarly, *TCF4* was highly expressed in BPs in human stem cell-derived striatal organoids (**Fig. S1b** and **S1c**)^48^. Across species, *TCF4* expression decreased along a developmental trajectory from progenitors to neurons, with moderate expression in immature MSNs (**Fig. 1e** and **Fig. S1c**) and minimal expression in mature MSNs (**Fig. 1c,e**). Collectively, these results suggest that TCF4 may fulfill cell type- and temporally-specific functions during MSN development from LGE progenitors.

### TCF4 choreographs pluripotency and neurodevelopmental gene expression programs in the striatum

Given that TCF4 regulates neurodevelopment through its transcriptional targets^49,50^, we endeavored to systematically characterize the targets of TCF4 in the developing striatum. To accomplish this, we employed a genetically engineered mouse model in which one *Tcf4* allele contains a frameshift-inducing *lox-STOP-lox* (LSL) cassette, resulting in heterozygous LOF (**Fig. 2a**). This model has been utilized previously to illuminate neurophysiological and behavioral deficits in the context of PTHS^51^. Importantly, insertion of the LSL cassette directly upstream of the conserved bHLH coding region (exons 18-20) disrupts transcriptional activity for all isoforms of TCF4^52^. We devised a breeding strategy to yield balanced cohorts of litter-matched male and female mice, from which we microdissected the striatum at E18.5 (**Fig. 2a**). This represents a developmental stage at which the bulk of both AP- and BP-dependent neurogenesis has occurred^16^, enabling assessment of transcriptional dynamics in cells arising from each progenitor pool.

**Figure 2.**
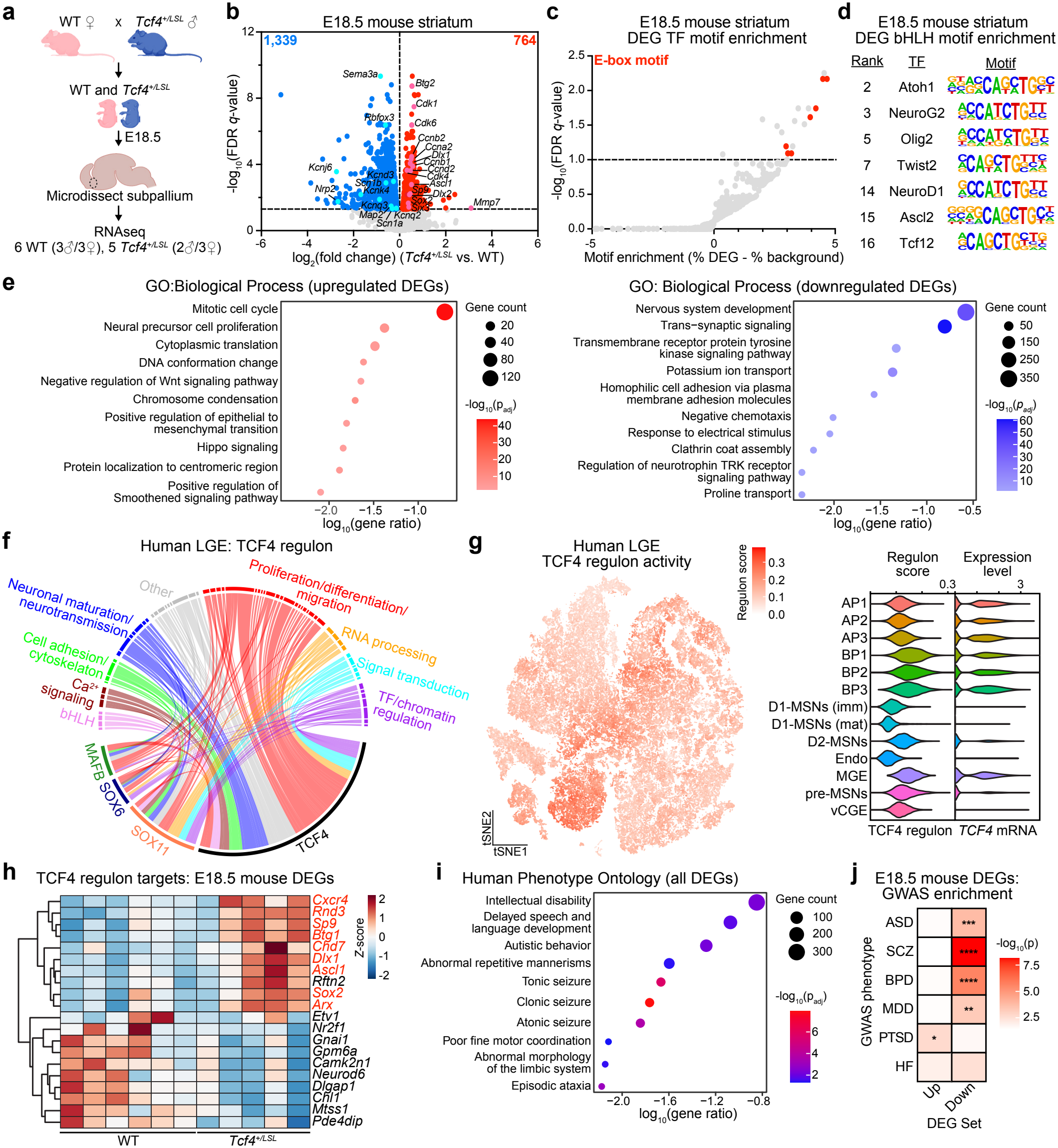
TCF4 choreographs pluripotency and neurodevelopmental gene expression programs in the striatum. **a**, Schematic overview of breeding and tissue isolation for striatal RNAseq. **b**, Volcano plot showing significantly upregulated (red) and downregulated (blue) genes in the striatum of *Tcf4*^*+/LSL*^ compared to WT E18.5 mice. Numbers of up- and downregulated DEGs are indicated in the top corners. Genes involved in proliferation, stem/progenitor cell identity, neuronal specification, and neuronal excitability are shown in pink (upregulated) and cyan (downregulated) and labeled with their gene symbols. Horizontal dotted line represents a false discovery rate (FDR) of 0.05. **c**, Scatter plot showing enrichment of canonical bHLH binding motifs (E-box; red) in the promoter regions of DEGs shown in (b). Dotted line represents FDR=0.1. **d**, Consensus sequences and canonical TF identities for significantly enriched E-box motifs shown in (c). **e**, Dot plots showing significantly enriched Gene Ontology (GO) Biological Process terms among upregulated (left) and downregulated (right) DEGs. Dot size indicates number of DEGs that overlap each GO term. Dot color indicates FDR. x-axis shows log_10_(gene ratio), which is the ratio of DEGs in a given GO term to the total number of genes in each DEG set. **f**, Circos plot depicting network architecture of TCF4 regulon in human LGE. Target genes are grouped and colored by functional category. Shared targets for putative TCF4-regulated TFs (MAFB, SOX6, SOX11) are also shown to illustrate potential transcriptional feedforward mechanisms initiated by TCF4. Arc thickness indicates strength of predicted regulatory interactions between a TF and target. **g**, Left: tSNE feature plot depicting TCF4 regulon activity across all cells in human LGE. Color scale represents predicted regulon activity (regulon score). Right: violin plot showing *TCF4* mRNA expression and TCF4 regulon activity across cell types. **h**, Heatmap showing expression of TCF4 regulon targets that are also differentially expressed between WT and *Tcf4*^*+/LSL*^ mice. Colors represent Z-score of normalized expression for a given gene. Genes highlighted in red text have established roles in stem/progenitor cell maintenance or differentiation. **i**, Dot plot showing terms from the Human Phenotype Ontology (HPO) that are enriched among DEGs in *Tcf4*^*+/LSL*^ mouse striatum. Enrichment analysis included both up- and downregulated DEGs. **j**, Heatmap showing enrichment of DEGs among genes associated with ASD, SCZ, BPD, MDD, and PTSD. Heart failure (HF) is included as a CNS-extrinsic control that has not been previously associated with TCF4 variation.

We collected RNA from the striatum of male and female, wild type (WT) and *Tcf4*^*+/LSL*^ mice and, after validating successful isolation of striatal tissue with minimal cortical contamination (**Fig. S2a**), performed gene expression profiling by RNA sequencing (RNAseq). By examining reads mapping to exons downstream of the LSL insertion site, we confirmed that *Tcf4* expression was reduced in the striatum of *Tcf4*^*+/LSL*^ compared to WT mice (**Fig. S2b**). More broadly, our analysis identified 2,103 differentially expressed genes (DEGs), with 764 genes upregulated and 1,339 genes downregulated in *Tcf4*^*+/LSL*^ animals (**Fig. 2b** and **Table S2**). These genes were enriched for bHLH consensus motifs (E-boxes) in proximal regulatory regions (**Fig. 2c-d**), consistent with a direct role for TCF4 in regulating their expression. Notably, this set of genes included several (*Kcnd3, Kcnj6, Kcnk4, Kcnq2, Kcnq3, Scn1a, Scn1b, Scn2a*) that encode ion channel subunits (**Fig. 2b**), in line with previous work documenting excitability deficits concomitant with altered sodium and potassium channel expression following *Tcf4* heterozygous knockout^53^. In addition, we observed decreased expression of markers of synaptically mature neurons (*Map2* and *Rbfox3*, which encodes the neuronal marker NeuN) and increased expression of NPC (*Sox2, Btg2*) and IP markers (*Ascl1, Dlx1, Dlx2*) (**Fig. 2b**). More globally, upregulated DEGs were enriched in transcriptional signatures associated with cell cycle progression, NPC proliferation, stem cell plasticity, and signaling pathways (Wnt, Hedgehog) with known roles in progenitor establishment and maintenance (**Fig. 2e** and **Table S3**)^54^. In contrast, downregulated DEGs were enriched in transcriptional programs related to synaptogenesis and synaptic plasticity, neurotransmission, neurotrophin signaling, and ion transport and excitability (**Fig. 2e** and **Table S3**). Taken together, these results indicate a potential role for TCF4 in mediating the generation of electrophysiologically and synaptically mature neurons from striatal progenitors. Given the diversity of striatal progenitors and their conservation between mice and humans (**Fig. S1a**), we next interrogated the activity and specificity of TCF4-dependent transcriptional networks across cell types in the human LGE. To do so, we utilized the gene regulatory network (GRN) construction algorithm SCENIC^55^, which infers gene expression modules driven by individual TFs and computes a per-cell activity score based on the proportion and relative expression of a TF and its putative targets. Adopting an unbiased approach in which the entire TF space was explored across all cell types, we found that TCF4 coordinates a GRN composed of 70 genes that is most highly active in progenitors (**Fig. 2f** and **Table S4**), particularly *ASCL1*^*+*^/*DLX2*^*+*^ BPs, among LGE-intrinsic cell types (**Fig. 2g**). Furthermore, 20 of these genes were differentially expressed in the striatum of E18.5 *Tcf4*^*+/LSL*^ mice (**Fig. 2h**), many of which have been previously linked to NPC/IP self-renewal, maintenance, and differentiation^56–58^. Finally, to examine connections between TCF4-dependent gene expression in the striatum and TCF4-associated neurologic disease, we carried out phenotypic enrichment analysis using the Human Phenotype Ontology (HPO)^59^ coupled with genetic association analysis using the MAGMA workflow^60^. Remarkably, TCF4-dependent DEGs were highly overrepresented in gene sets associated with many of the hallmark signs and symptoms of PTHS, including seizures, autism-like behaviors, intellectual disability, and language impairment (**Fig. 2i**). Of note, these genes were also linked to abnormal development of the limbic system, which includes the ventral striatum. Moreover, up- and downregulated DEGs showed distinct enrichment patterns among risk genes for ASD^61^, SCZ^62^, BPD^63^, major depressive disorder (MDD)^64^, and post-traumatic stress disorder (PTSD)^65^ (**Fig. 2j**). Importantly, each of these conditions is developmentally influenced^2^ and has previously been associated with TCF4 genetic variation^66^. Collectively, these findings implicate TCF4 as a highly active and clinically relevant transcriptional effector in the developing striatum, where it mediates gene expression networks that balance progenitor self-renewal with neuronal differentiation.

### In vitro modeling enables longitudinal assessment of TCF4 function during striatal neurogenesis

TCF4 has been shown to govern the generation and maturation of anatomically and neurochemically diverse classes of neurons^46,67^. At the molecular level, these events are actuated *via* transcriptional programs operating in progenitor populations that give rise to these various neuronal subtypes. Motivated by our observations that TCF4 is enriched in progenitors and controls neurogenic gene expression in the developing striatum (**Fig. 1** and **Fig. 2**), we sought to explore its potential mechanistic contributions to distinct stages of striatal neurogenesis. To achieve this, we refined a protocol for the *in vitro* differentiation of mature MSN-like neurons from human NPCs through the recreation of region-specific morphogen gradients (**Fig. 3a**). This protocol was adapted from previous reports^68,69^ with the addition of (1) temporally integrated rostro-ventralization and lateralization steps under enriched stem/progenitor culture conditions, (2) an extended neuronal maturation period that was completely uncoupled from early morphogenesis, and (3) rigorous validation to ensure the progression of molecularly defined striatal IPs through well-ordered MSN developmental trajectories.

**Figure 3.**
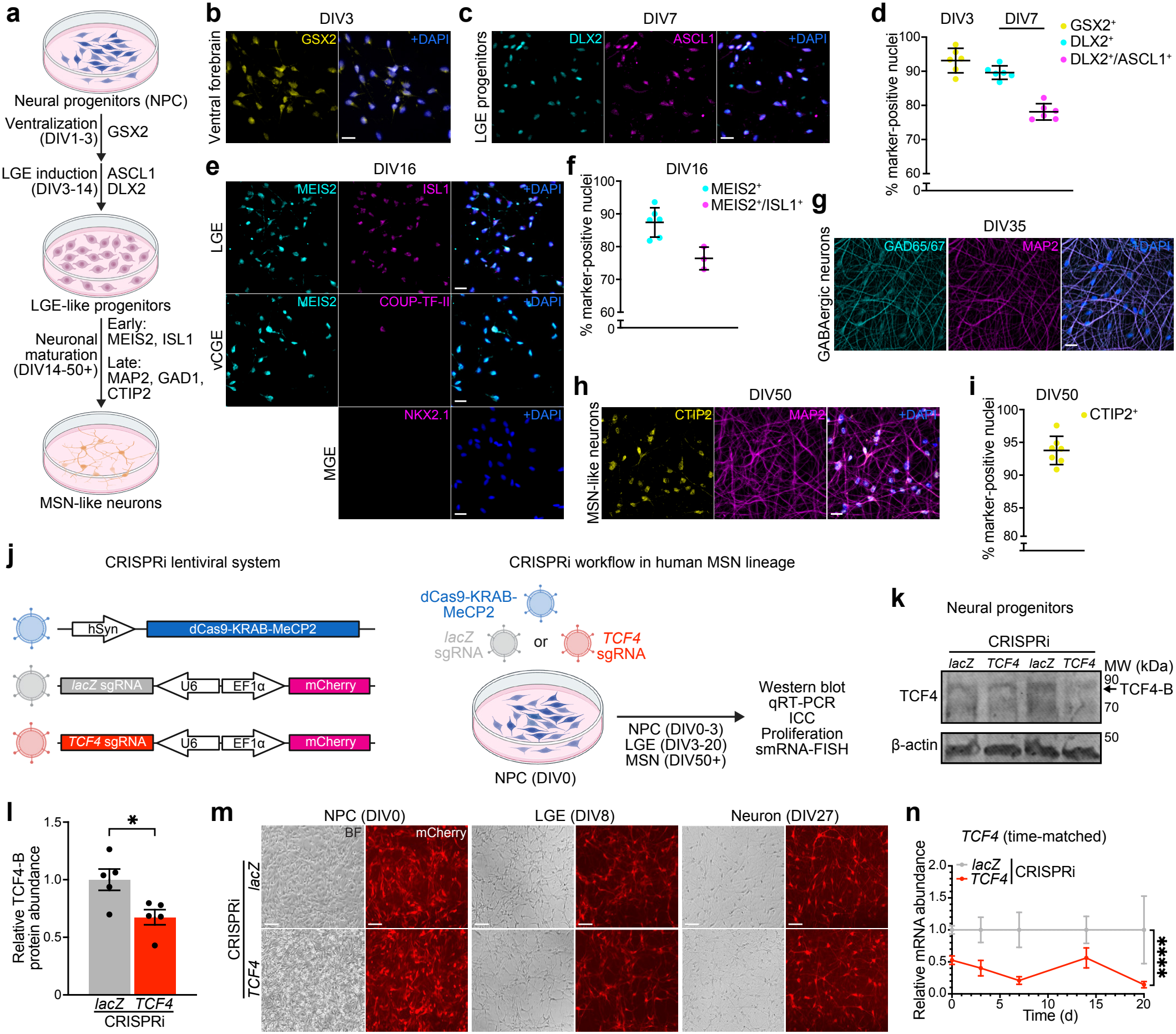
*In vitro* modeling enables longitudinal assessment of TCF4 function during striatal neurogenesis. **a**, Schematic overview of *in vitro* differentiation of human NPCs into MSN-like neurons. Differentiation is subdivided into ventral forebrain- and LGE-like progenitor phases, followed by terminal neuronal differentiation and maturation. Duration (in DIV) and molecular markers for each phase are listed. **b and c**, Representative images of (b) GSX2 or (c) ASCL1 and DLX2 expression in LGE-like progenitors at the indicated differentiation time points. Scale bars: 25 μm. **d**, Quantification of LGE TF expression represented in (b) and (c). *n*=6 visual fields per marker (23,347 nuclei for GSX2, 9,116 nuclei for ASCL1/DLX2). **e**, Representative images showing expression of the indicated LGE (top), ventral CGE (vCGE; middle), and MGE (bottom) lineage-defining TFs. NPC differentiation induced an LGE-like identity with minimal acquisition of CGE or MGE markers. Scale bars: 25 μm. **f**, Quantification of LGE TF expression represented in (e). *n*=6 visual fields (14,404 nuclei) for MEIS2, *n*=3 visual fields (8,286 nuclei) for ISL1. **g and h**, Representative images showing emergence of mature (MAP2^+^) GABAergic (GAD65/67^+^) neurons at intermediate maturation (g). At terminal maturation, these neurons also expressed the MSN lineage-defining TF CTIP2 (h). Scale bars: 25 μm. **i**, Quantification of MSN marker expression represented in (h). *n*=7 visual fields (17,548 nuclei). **j**, Left: schematic depiction of neuronal lineage-optimized CRISPRi system, consisting of dual lentiviruses expressing CRISPRi effector protein (dCas9-KRAB-MeCP2) and single guide RNA (sgRNA). *lacZ* serves as a nontargeting sgRNA control, while mCherry serves as a reporter of CRISPRi transduction and retention. Right: workflow schema for stable generation, *in vitro* differentiation, and downstream utilization of CRISPRi-expressing human NPC derivatives. **k and l**, Representative images (k) and quantitation (l) of full-length TCF4 (TCF4-B) protein abundance in undifferentiated NPCs transduced with the indicated CRISPRi constructs. *n*=5 per genotype. **m**, Representative brightfield (BF) and fluorescent (mCherry) images of NPCs and their derivatives transduced with the indicated CRISPRi constructs. Timepoints represent undifferentiated NPCs (DIV0), mid-LGE induction (DIV8), and early-to-mid neuronal maturation (DIV27). Scale bars: 100 μm. **n**, Longitudinal qRT-PCR of *TCF4* expression during differentiation of human NPCs harboring the indicated CRISPRi constructs. CRISPRi maintains persistent knockdown of *TCF4* that mimics haploinsufficiency (i.e., ≥50% reduction compared to *lacZ* control). *n*=4 per cell line per time point. In (l) and (n), \**p* < 0.05, \*\*\*\**p* < 0.0001, two-sided Mann-Whitney *U* test (l) or two-way ANOVA with Holm-šídák correction (n).

As proof of principle, we executed this protocol using the genetically immortalized human fetal NPC line, ReNcell VM^70^. Induction of a rostroventral forebrain-like state using a combination of Sonic hedgehog (SHH) and the endogenous Wnt inhibitor Dickkopf-1 (DKK-1) resulted in early and robust expression of the LGE NPC marker, GSX2 (**Fig. 3b,d**). The addition of Activin A^71^ yielded a highly pure ASCL1^+^/DLX2^+^ population reminiscent of striatal BPs (**Fig. 3c-d**). Importantly, after cessation of morphogen exposure and a brief period of neuronal maturation, a substantial proportion of cells expressed the neurodevelopmental TF MEIS2, which promotes MSN fate specification in the LGE and is expressed across progenitor and MSN maturation states (**Fig. 3e-f**)^72^. In addition to the LGE, MEIS2 is expressed in a subdomain of the CGE^73^. Therefore, to distinguish between LGE and CGE patterning, we probed expression of MEIS2 together with the MSN lineage-defining TF, ISL1, or the CGE-specific TF, COUP-TF-II (encoded by the gene *NR2F2*; see **Fig. 1e**). In addition, to gauge off-target differentiation of MGE derivatives, we probed for expression of the MGE marker, NKX2.1 (see **Fig. 1e**)^68^. These experiments collectively confirmed high-yield differentiation of an MSN-like lineage (MEIS2^+^/ ISL1^+^) with minimal CGE- (MEIS2^+^/COUP-TF-II^+^) or MGE-like (NKX2.1^+^) off-targets (**Fig. 3e-f**). Ultimately, these cells gave rise to mature GABAergic neurons (**Fig. 3g**) that strongly expressed the canonical MSN protein, CTIP2 (encoded by the gene *BCL11B*) (**Fig. 3h-i**)^74^. Of note, across multiple differentiation time points, we saw no evidence of emergent astrocyte (**Fig. S3a**) or oligodendrocyte (**Fig. S3b**) lineages. This approach thus provides a robust method for generating high-purity progenitor and neuronal cultures that recapitulate MSN developmental trajectories.

We leveraged this system to examine to what extent TCF4 impacts discrete stages of MSN development by depleting *TCF4* expression in NPCs and performing phenotypic assessments across differentiation. *TCF4* depletion was accomplished using our established CRISPR interference (CRISPRi) platform (**Fig. 3j**), in which a neuronal lineage-optimized, catalytically deactivated Cas9 (dCas9) enzyme fused to a bipartite transcriptional repressive domain (KRAB-MeCP2) is virally co-delivered to target cells with a gene-specific single guide RNA (sgRNA) and a fluorescent reporter (mCherry)^75^. Using this system with a *TCF4*-specific sgRNA, we observed a ~30% reduction in TCF4 protein abundance in undifferentiated NPCs (**Fig. 3k-l**). Moreover, across differentiation, we achieved long-lasting CRISPR construct retention (**Fig. 3m**) accompanied by a ~50% reduction in *TCF4* expression (**Fig. 3n**), mimicking the effects of PTHS-associated heterozygous LOF mutations. Together, these results demonstrate the feasibility of stable TCF4 genetic manipulation in a developmentally fidelitous model of MSN neurogenesis.

### TCF4 coordinates the establishment and maintenance of molecularly defined striatal progenitor populations

TCF4 orchestrates transcriptional programs in the developing striatum that are associated with stem cell proliferation and plasticity (**Fig. 2e**). Moreover, these programs appear to operate preferentially in a subset of striatal IPs (**Fig. 2g**). To investigate whether these TCF4-driven networks potentiate specific features of IP population dynamics, we carried out predictive modeling using transcriptomic profiles of the developing striatum paired with molecular and functional assays designed to measure the effects of TCF4 depletion on progenitor identity and self-renewal. Initially, we sought to computationally model cell type-specific developmental disruptions resulting from TCF4 depletion in the human LGE (see **Fig. 1d**). We built these models using CellOracle^76^, a machine learning pipeline that reconstructs developmental trajectories between cell states and predicts regulatory relationships between genetic perturbations and cell fate transitions. Importantly, *in silico* perturbation propagates gene expression changes in both TFs and their predicted targets (see **Table S4**), enabling simulation of transcriptional network disruptions instituted by TF modulation. Applying this approach, we observed developmentally coherent trajectories originating at APs and terminating at mature D1- and D2-MSNs, passing intermediately through BP and immature neuronal states (**Fig. 4a**) in line with previous observations of typical striatal development^16,47^. Moreover, we were able to faithfully reproduce the effects of lineage-defining TF loss (**Fig. S4a-b**) in a highly brain region-specific manner (**Fig. S4c-d**). Remarkably, simulating *TCF4* heterozygous LOF dramatically reshaped the predicted developmental landscape of the LGE, redirecting D1-MSN neurogenic trajectories to converge on BP cell states (**Fig. 4b** and **Fig. S4e-f**). Because TCF4 appears to be most highly active in BPs (**Fig. 2g**), these findings suggest a mechanism whereby TCF4 destabilizes the progenitor state to promote D1-MSN differentiation. Indeed, TCF4 was among the top TFs predicted to destabilize BP cell identity (**Fig. 4c** and **Fig. S4g**). The stability of progenitor states is determined by an intricate balance between their production, self-renewal, and differentiation. Many of these putative BP-destabilizing TFs (*e*.*g*., ASCL1, DLX1) are known to influence multiple determinants of progenitor plasticity during striatal development^77^. Along the same lines, *TCF4* LOF was predicted to divert D1-MSN neurogenesis (**Fig. 4b**) while simultaneously inducing expansion of specific BP subpopulations (**Fig. 4d**), suggesting a multifaceted role for TCF4 in regulating MSN neurogenesis and BP self-renewal.

**Figure 4.**
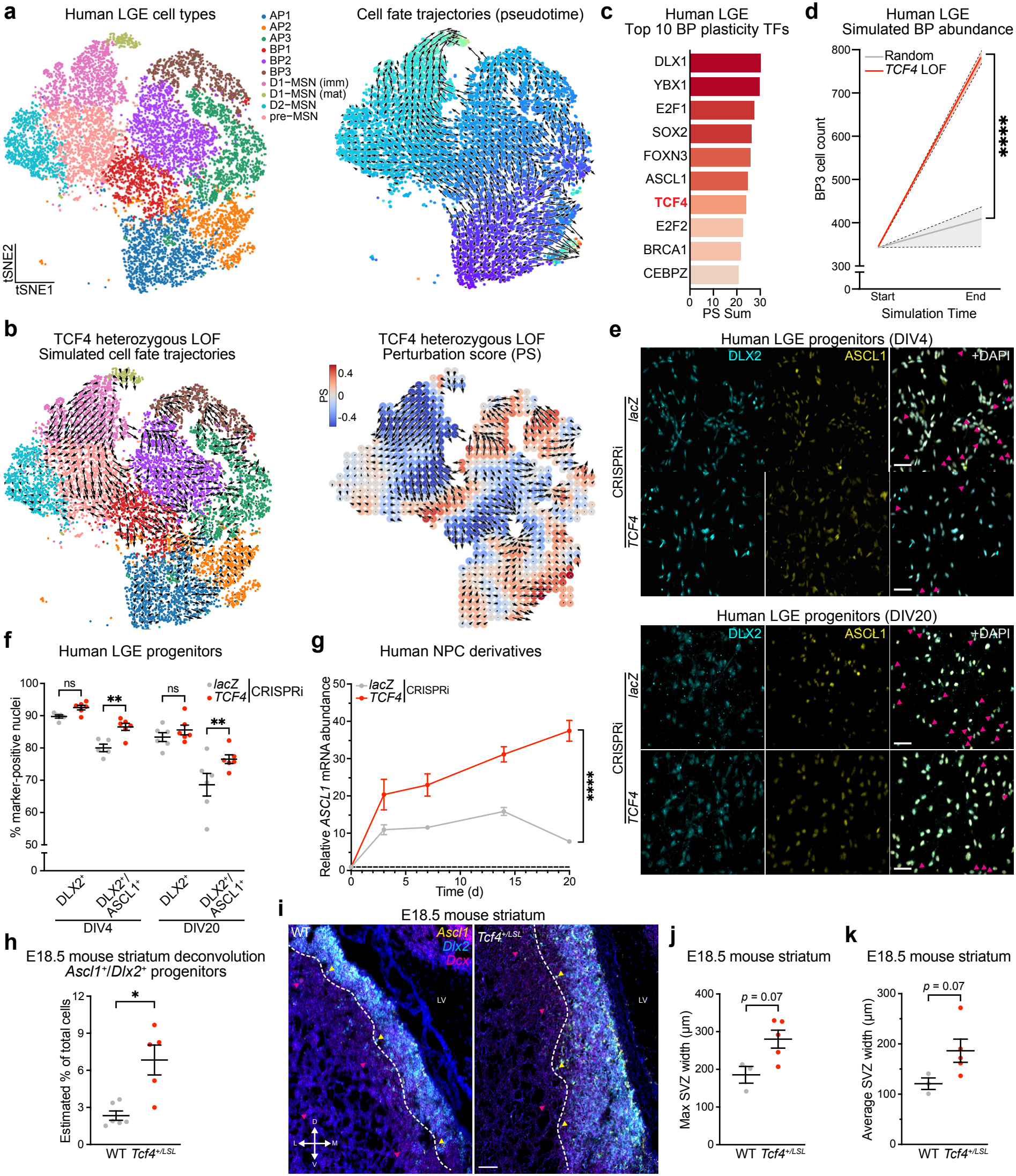
TCF4 promotes the establishment and maintenance of molecularly defined striatal progenitor populations. **a**, Left: tSNE embedding of cell types identified by snRNAseq of the human fetal LGE. Non-LGE derivatives (MGE, CGE, and endothelial cells) have been removed. Right: superposition of pseudotime gradient (color) and typical developmental trajectories (arrows) calculated from snRNAseq expression data. During typical development, there is a well-ordered progression from APs to BPs and from progenitors to MSNs, passing through the pre-MSN state. APs and BPs give rise to both D1- and D2-MSNs. **b**, Left: simulated developmental trajectories following *in silico* reduction of *TCF4* expression by 50 percent, consistent with a heterozygous LOF. Simulations account for changes in the expression of TCF4 as well as its predicted targets. Right: The developmental consequences of TCF4 loss can be quantified using a perturbation score (PS), which represents the magnitude and direction of particular cell fate trajectories. A positive PS (red) indicates convergence on a particular cell state, while a negative PS (blue) indicates divergence from a cell state. **c**, Bar plot showing the top 10 TFs predicted to promote LGE BP plasticity, as determined by simulating heterozygous LOF *in silico*. The predicted regulatory importance is quantified by the sum of positive PS values across BP populations, with a positive PS indicating cell fate acquisition or maintenance secondary to TF knockdown. TCF4 is highlighted in red. **d**, BP3 abundance predicted by Markov chain Monte Carlo simulations using random cell state transition probabilities (gray) or probabilities calculated following *TCF4 in silico* perturbation (red). Colored lines depict average cell count obtained at the conclusion (“End”) of 10 independent simulations. Shaded regions depict the range of simulated cell counts. All simulations began with the same number of cells (“Start”). **e**, Representative fluorescent images of early (DIV4) and late (DIV20) LGE progenitor cultures stained for ASCL1 and DLX2 proteins. Arrowheads indicate the sparser DLX2^+^/ASCL1^−^ population. Scale bars: 50 μm. **f**, Quantitation of ASCL1^+^/DLX2^+^ BP-like cells represented in (e). *TCF4* knockdown induces a proportional expansion of the ASCL1^+^/DLX2^+^ population compared to *lacZ* control without a significant change in total DLX2^+^ cell abundance. Data are represented as percentage of total nuclei that are ASCL1^+^/DLX2^+^. *n*=5-6 visual fields per group (9,331 nuclei for *lacZ* DIV4, 22,343 nuclei for *lacZ* DIV20, 10,592 nuclei for *TCF4* DIV4, 21,630 nuclei for *TCF4* DIV20). **g**, Longitudinal qRT-PCR of *ASCL1* expression during *in vitro* differentiation of human NPCs transduced with the indicated CRISPRi constructs. Following *TCF4* depletion, *ASCL1* is markedly upregulated during initial BP morphogenesis and throughout BP maintenance and early neurogenesis compared to *lacZ* control. *n*=4 (DIV0), *n*=8 (all other time points) per genotype. **h**, Cellular deconvolution of striatal RNAseq from E18.5 WT and *Tcf4*^*+/LSL*^ mice predicts an increase in *Ascl1*^*+*^/*Dlx2*^*+*^ progenitors *in vivo* with *Tcf4* heterozygous LOF. *n*=6 (3M/3F) for WT, 5 (2M/3F) for *Tcf4*^*+/LSL*^. **i-k**, Representative stitched images (i) and quantitation of maximum (j) and average (k) SVZ width in WT and *Tcf4*^*+/LSL*^ mice using RNAscope. In (i), dashed lines represent the SVZ lateral border, as defined by the presence of *Ascl1*^*+*^/*Dlx2*^*+*^ cells (yellow arrowheads). Doublecortin (*Dcx*) marks maturing neurons, which migrate from the SVZ ventrolaterally into the striatum (magenta arrowheads). Arrows show dorsal-ventral (D-V) and medial-lateral (M-L) axes. Scale bar: 100 μm. LV: lateral ventricle. In (j) and (k), *n*=3 (2M/1F) for WT, 5 (3M/2F) for *Tcf4*^*+/LSL*^. In (d), (f), (g), (h), (j), and (k), \**p* < 0.05, \*\**p* < 0.01, \*\*\*\**p* < 0.0001, two-way ANOVA with Holm-šídák correction (panels d, f, and g) or two-sided Mann-Whitney *U* test (panels h, j, and k). ns: not significant.

Bolstered by these predictions, we leveraged our human *in vitro* MSN neurogenesis paradigm in parallel with our *Tcf4* LOF mouse model to experimentally validate TCF4-dependent striatal progenitor plasticity. *In vitro*, TCF4 depletion elicited early and sustained overexpansion of ASCL1^+^/DLX2^+^ BP-like cells, extending into the neuronal specification period (**Fig. 4e-f**). Importantly, the abundance of total DLX2^+^ cells was unchanged as a function of TCF4 expression (**Fig. 4f**), implying reciprocal attenuation of the ASCL1^−^/ DLX2^+^ population, which resembles immature MSNs (see **Fig. 1e**)^16^. These changes corresponded to a sustained increase in *ASCL1* transcript abundance throughout progenitor specification and early neuronal differentiation (**Fig. 4g**). To parse these phenomena *in vivo*, we first performed cellular deconvolution of our RNAseq dataset derived from WT and *Tcf4*^*+/LSL*^ mice (**Fig. 2**) using BayesPrism^78^, which employs Bayesian inference to impute relative cell type proportions in bulk RNA-sequenced biological samples using a single-cell reference. As a reference, we utilized a developmental atlas of the mouse striatum (**Fig. 1b**). To validate our approach, we began by cross-referencing cell types in which TCF4 is known to function as a developmental regulator, such as GABAergic interneurons^33^ and members of the oligodendrocyte lineage^79^. In line with these, *Tcf4* depletion yielded concurrent underrepresentation of interneurons (**Fig. S5a**) and mature oligodendrocytes (**Fig. S5b**) in our bulk RNAseq dataset. Strikingly, we saw significant overrepresentation of *Ascl1*^+^/*Dlx2*^+^ progenitors (*i*.*e*., BPs) in *Tcf4*^*+/LSL*^ compared to WT mice (**Fig. 4h**). We observed a similar shift in a separate analysis using a human striatal organoid reference dataset (**Fig. S5c**). We selected striatal organoids as a human-derived reference because, in contrast to the LGE during the first trimester (**Fig. 1d**), they contain astrocytes and oligodendrocytes (**Fig. S1b**), which we expect to be present in the murine striatum at E18.5^80^. Crucially, we validated these observations *in situ* in the SVZ of *Tcf4*^*+/LSL*^ mice, revealing a marked expansion of the SVZ that was densely populated by *Ascl1*^*+*^/*Dlx2*^*+*^ cells (**Fig. 4i-k**). Taken together, these findings suggest a conserved role for TCF4 in regulating basal progenitor plasticity during striatal development.

### TCF4 governs striatal progenitor self-renewal

Persistent overexpansion of progenitors can occur through multiple mechanisms, including blocked differentiation and increased self-renewal^81^. Of note, TCF4 has been shown to influence both progenitor self-renewal and differentiation capacity^36,82^. Prompted by our findings that TCF4 regulates gene expression programs related to proliferation (**Fig. 2e)** together with our prediction that TCF4 LOF disrupts MSN specification (**Fig. 4b**), we sought to ascertain to what extent each of these mechanisms contributes to TCF4-dependent progenitor dynamics. First, by calculating a proliferation index (PI) derived from a transcriptional signature related to DNA replication and cell cycle progression (see Methods), we uncovered evidence of proliferative heterogeneity across IPs in the human LGE (**Fig. 5a**). Intriguingly, a subset of BPs (BP2 and BP3) in which TCF4 exerts its greatest regulatory activity (**Fig. 2g**) exhibited the highest PI among all IPs. This association between BP identity and high PI was maintained across diverse rodent- (**Fig. S6a**) and human-derived systems (**Fig. S6b**). Furthermore, in our *in vitro* neurogenesis model, *TCF4* knockdown increased proliferation following induction of BP morphogenesis, as measured by incorporation of the chemically modified nucleoside 5-ethynyl-2′-deoxyuridine (EdU) during DNA synthesis (**Fig. 5b-c**). Altogether, these data indicate that augmented proliferation contributes to BP expansion brought on by TCF4 depletion. More broadly, they highlight a potential role for TCF4 in promoting the fate specification of highly proliferative BP subtypes.

**Figure 5.**
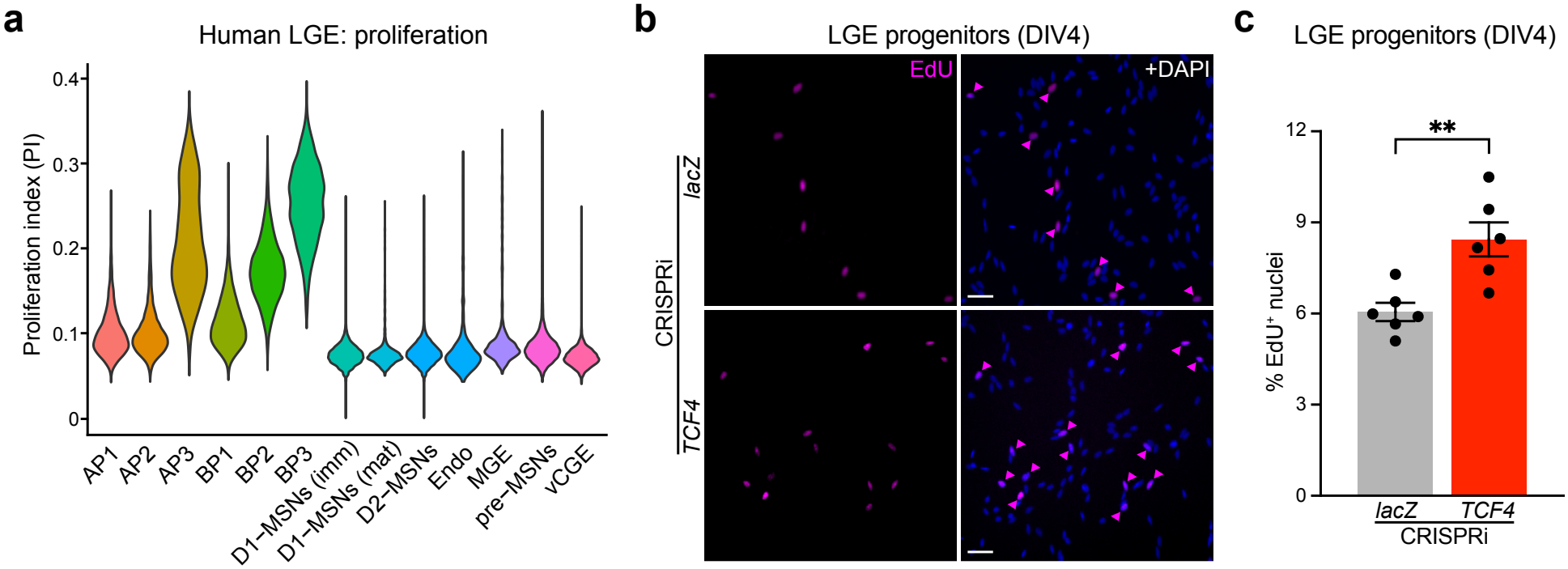
TCF4 governs striatal progenitor self-renewal. **a**, Violin plot showing cell type-specific proliferation index (PI) values in human LGE. Subpopulations of APs (AP3) and BPs (BP2, BP3) have the highest proliferation indices. **b**, Representative fluorescent images of *in vitro* differentiated human LGE progenitors showing increased proliferation (as indicated by EdU labeling in magenta) following *TCF4* CRISPRi compared to *lacZ* control. Arrowheads indicate EdU^+^ nuclei. Scale bars: 50 μm. **c**, Quantitation of EdU incorporation in human LGE progenitors represented in (b). Data are represented as percentage of total nuclei per visual field that are EdU^+^. *n*=6 visual fields per group (37,112 nuclei for *lacZ*, 45,003 nuclei for *TCF4*). \*\**p* < 0.01, two-sided Mann-Whitney *U* test.

### TCF4 regulates medium spiny neuron subtype specification

Neuronal specification from defined progenitors exhibits exquisite molecular and spatiotemporal organization. Conversely, impeding progenitor differentiation can abrogate the emergence of their neuronal derivatives. In the striatum, the relationships between specific progenitor and MSN populations remain incompletely understood. Given that TCF4 loss dysregulates striatal BP self-renewal (**Fig. 4-5**) and that subsets of these BPs may give rise to particular MSN subtypes (**Fig. 4a-b**), we reasoned that this aberrant self-renewal phenotype may be perpetuated at the expense of proper MSN specification. More precisely, we hypothesized that TCF4 promotes the specification of D1-MSNs and that disruption of TCF4 function induces a D1-MSN differentiation blockade (**Fig. 4c-d**). To test this, we first returned to the human LGE, where TCF4 was predicted to be among the top D1-MSN-promoting TFs (**Fig. 6a**). In these analyses, TCF4 exhibited high connectivity in D1-MSNs (**Fig. S7a-b**), which is consistent with strong cell type-specific GRN activity^83^. Moreover, simulating TCF4 loss severely biased MSN fate specification in favor of D2- over D1-MSNs (**Fig. 6b** and **Fig. S7c**). Based on these predictions, we examined MSN subtype abundance as a function of TCF4 expression at the termination of our *in vitro* neurogenesis protocol. Remarkably, *TCF4* depletion during MSN differentiation mirrored the predicted effect on subtype specification, resulting in a D2-biased distribution (**Fig. 6c-d**). Accompanying this disequilibrium was time- and TCF4-dependent upregulation of the D2-MSN lineage-defining TF *SIX3* (**Fig. S8a**). *Six3*, along with the D2-defining TF *Sp9*, were also significantly upregulated in the striatum of E18.5 *Tcf4*^*+/LSL*^ mice (**Fig. S8b**). These TFs independently and cooperatively promote D2- over D1-MSN specification^84,85^, underscoring a potential mechanism by which TCF4 may govern MSN specification through suppression of D2-promoting transcriptional targets.

**Figure 6.**
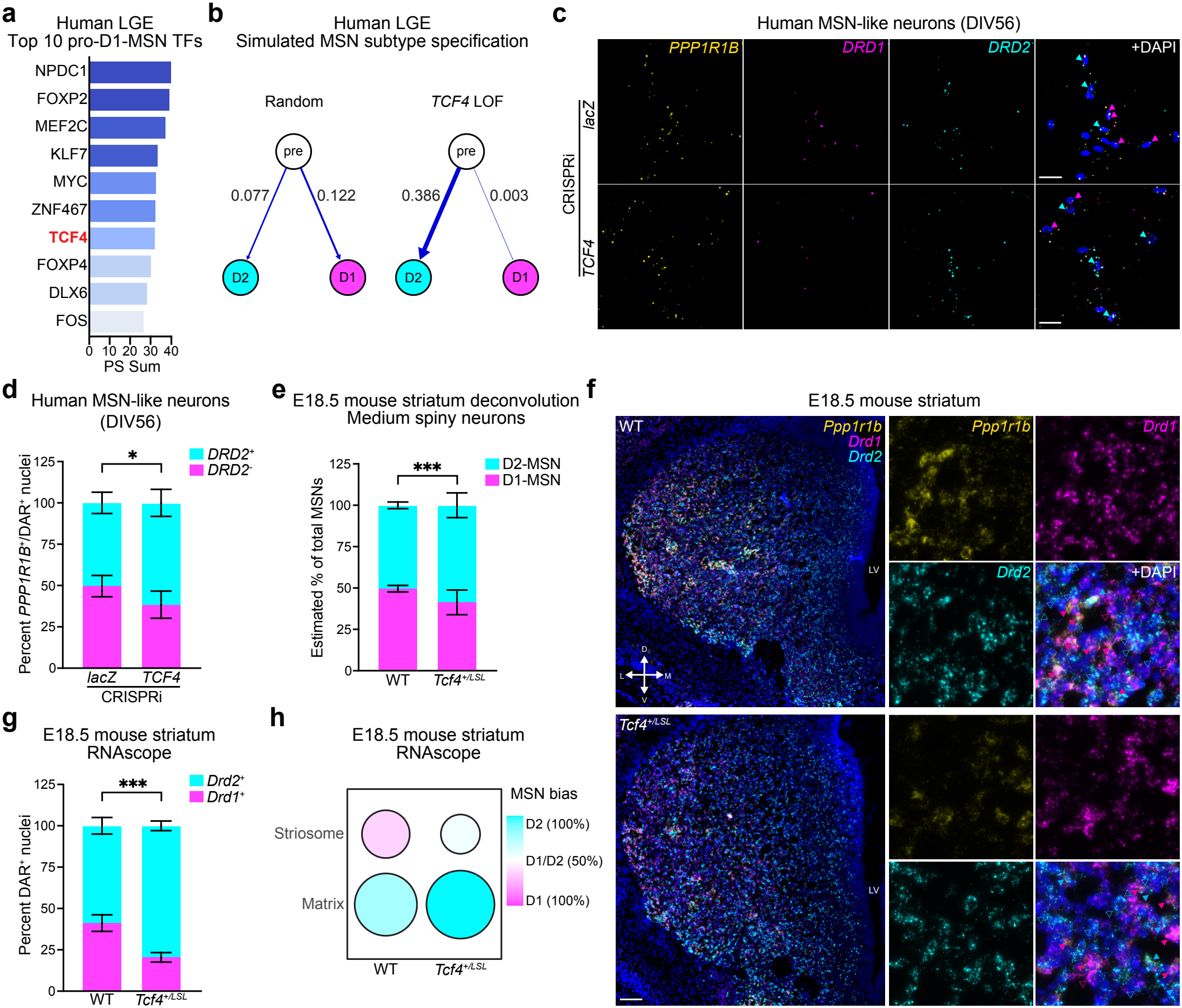
TCF4 regulates medium spiny neuron subtype specification. **a**, Bar plot showing the top 10 TFs predicted to promote D1-MSN fate specification, as determined by simulating heterozygous LOF *in silico*. The predicted regulatory importance is quantified by the sum of negative PS values across D1-MSNs, with a negative PS indicating disruption of cell fate acquisition secondary to TF knockdown. TCF4 is highlighted in red. **b**, Network diagrams depicting simulated differentiation outcomes of individual pre-MSNs (pre) following *TCF4* heterozygous LOF. Arrows are weighted by proportion of pre-MSNs adopting the indicated cell fate (D1, D2) in a Markov chain Monte Carlo simulation using *TCF4* LOF (right) or random (left) cell fate transition probabilities. **c**, Representative fluorescent images of mature (DIV56) MSN-like neuronal cultures following terminal differentiation of human NPCs transduced with the indicated CRISPRi constructs. Cultures were probed for D1- and D2-MSN markers using RNAscope. Arrowheads indicate *DRD1*^*+*^ (magenta) and *DRD2*^*+*^ (cyan) nuclei. Scale bar: 25 μm. DAR: DA receptor. **d**, Quantitation of MSN subtypes represented in (c). Data are presented as percentage of *PPP1R1B*^*+*^ nuclei per visual field that are either *DRD2*^*+*^ or *DRD2*^*-*^. *n*=14 visual fields (357 nuclei) for *lacZ*, 19 visual fields (413 nuclei) for *TCF4*. **e**, Cellular deconvolution of striatal RNAseq from E18.5 WT and *Tcf4*^*+/LSL*^ mice predicts an increase in D2-MSN relative abundance and reciprocal decrease in D1-MSN abundance *in vivo* with *Tcf4* heterozygous LOF. *n*=6 (3M/3F) for WT, 5 (2M/3F) for *Tcf4*^*+/LSL*^. **f**, Representative stitched (left) and high-magnification (40×, right) RNAscope images showing MSN populations by subtype (D1/D2, magenta/cyan arrowheads) and compartment (striosome/matrix, filled/open arrowheads) in WT and *Tcf4*^*+/LSL*^ mice. Arrows show dorsal-ventral (D-V) and medial-lateral (M-L) axes. Scale bar: 100 μm. LV: lateral ventricle. **g and h**, Quantitation of total (g) and compartment-specific (h) D1- and D2-MSN relative abundances in WT and *Tcf4*^*+/LSL*^ mice as depicted in (f). In (h), dots are colored based on the magnitude and direction of their MSN subtype bias. Dot size is proportional to the percentage of total MSNs residing in each compartment within a given genotype (*i*.*e*., sums to 100% for each genotype). In (g) and (h), *n*=3 animals (21,094 nuclei) for WT, 4 animals (26,830 nuclei) for *Tcf4*^*+/LSL*^. In (d), (e), and (g), \**p* < 0.05, \*\*\**p* < 0.001, two-way ANOVA (genotype × subtype interaction) with Holm-šídák correction (panel e) or Poisson generalized linear model (panels d and g).

To obtain a more comprehensive view of MSN specification *in vivo*, we utilized our *Tcf4* LOF mouse model. First, by examining deconvolved cell type estimates (see **Fig. 4h**), we found that *Tcf4*^*+/LSL*^ mice exhibited a D2-biased MSN profile (**Fig. 6e**), in line with our observations using human-derived models. *In situ*, nearly 80% of MSNs in *Tcf4*^*+/LSL*^ animals were D2-MSNs (**Fig. 6f-g**), a pronounced deviation from the balanced distribution that typically exists in the striatum^86^. Furthermore, we found that, in typically developing animals, the matrix compartment was preferentially populated by D2-MSNs while striosomes predominantly contained D1-MSNs (**Fig. 6f-h**), as described previously^10^. In contrast, loss of *Tcf4* resulted in contraction of the striosome compartment and skewing of both compartments toward D2-dominant distributions (**Fig. 6f-h**). For this analysis, we relied on the molecular marker *Ppp1r1b* (encoding the protein DARPP-32) to distinguish striosome from matrix. While this gene is expressed in the vast majority of mature MSNs and is commonly used as a pan-MSN marker in the adult striatum, it is an unequivocal marker of striosomes during embryonic and early postnatal development^74,87^. Collectively, our findings support a conserved mechanism whereby TCF4 coordinates a balance between the self-renewal and differentiation of striatal progenitors that generate D1-MSNs. Consequently, loss of TCF4 tips this balance away from differentiation, resulting in progenitor expansion and a reciprocal loss of D1-MSNs that manifests within both striosome and matrix compartments.

### A pathogenic TCF4 mutation disrupts striatal progenitor dynamics and MSN specification

*TCF4* LOF mutations cause PTHS, while common polymorphisms increase susceptibility to a host of neuropsychiatric conditions, including SCZ, MDD, BPD, and non-syndromic ASD through an unknown mechanism (**Fig. 2i-j**). While striatal dysfunction is believed to contribute to the pathophysiology of many of these conditions, the consequences of *TCF4* genetic variation on striatal neurodevelopment have not been studied in this context. Therefore, we sought to model striatal progenitor dynamics and MSN specification in a system exhibiting disease-relevant *TCF4* genetic alteration. As proof of principle, we applied our *in vitro* MSN neurogenesis paradigm to an induced pluripotent stem cell (iPSC) line derived from an individual with PTHS (**Fig. 7a**). This individual harbors a single-nucleotide substitution (c.520C>T) in exon 8 of the *TCF4* open reading frame, introducing a premature STOP codon (R174X) that severely truncates the protein and ablates its DNA binding and dimerization capacities^88^. After generating NPCs from these iPSCs (**Fig. S9a-b**), we performed adenine base editing (ABE) to restore the mutant *TCF4* reading frame (**Fig. 7a**). We chose base editing due to its relatively high efficiency compared to other single-nucleotide editing approaches, such as prime editing^89^, and the availability of reporters that enable enrichment of edited cells. Along these lines, we employed the dual-fluorescent ABE reporter system, XMAS-TREE^90^ (**Fig. S9c**), to enrich for cells containing functional editing machinery as a proxy for on-target editing. In this case, due to the absence of thymine base editors, the target editing site was antisense to the mutation site (**Fig. S9d**). Following transfection and enrichment of patient-derived NPCs with ABE and XMAS-TREE constructs (**Fig. S9e**), we observed a WT allele (c.520C) frequency of ~81% (**Fig. 7b**). This corresponded to an editing efficiency of ~62%, with minimal off-target substitutions detected in the protospacer sequence (**Fig. 7c**). Importantly, *TCF4* editing yielded an increase in full-length TCF4 protein of ~60% (**Fig. 7d-e**), consistent with the magnitude of editing efficiency. Thus, we successfully engineered isogenic cell lines for comparing developmental fidelity commensurate with *TCF4* mutation status.

**Figure 7.**
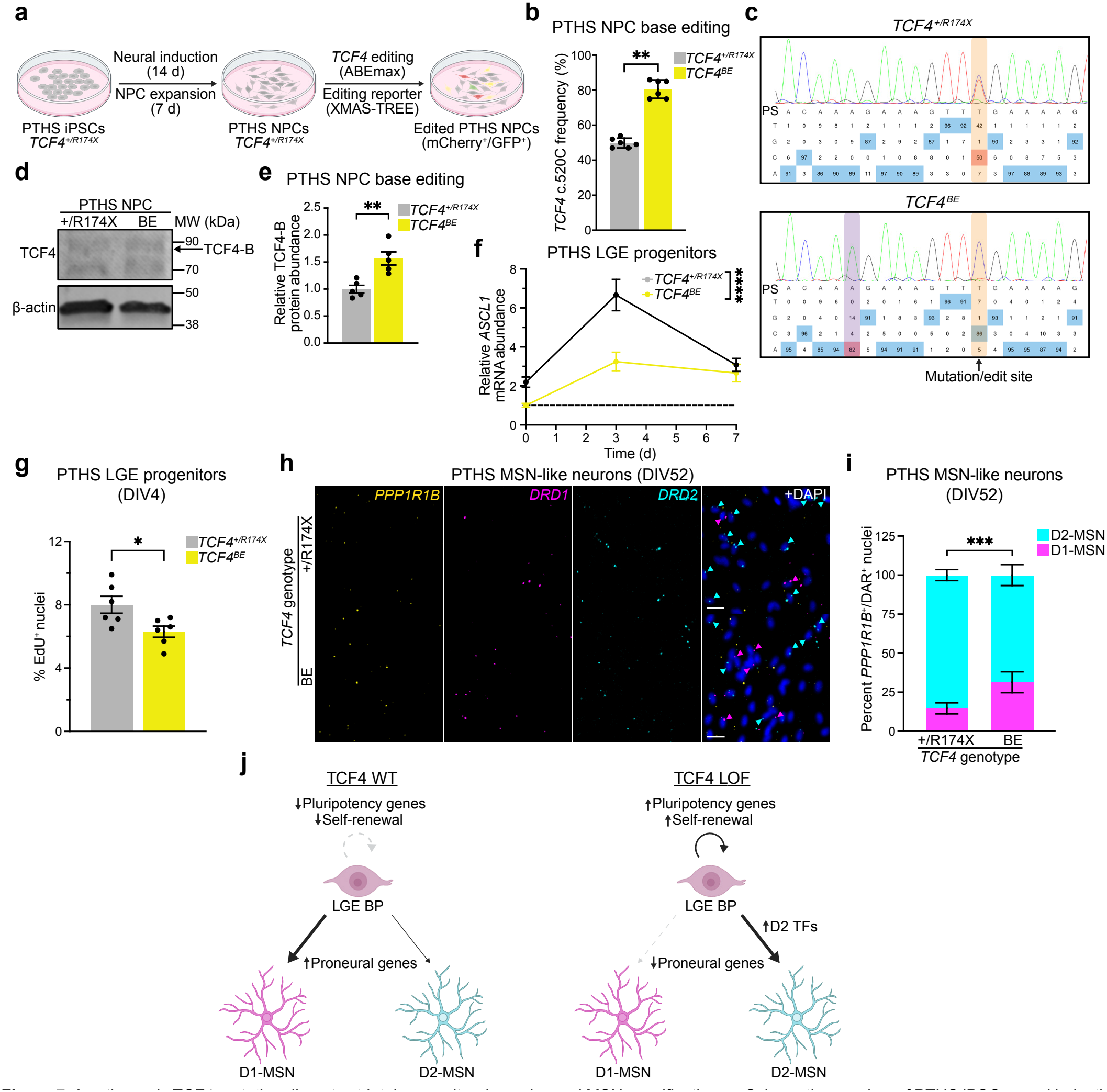
A pathogenic TCF4 mutation disrupts striatal progenitor dynamics and MSN specification. **a**, Schematic overview of PTHS iPSC neural induction and editing enrichment. NPCs were subjected to adenine base editing (ABEmax) with a target site antisense to the *TCF4* mutation site (*TCF4* sgRNA). Cells harboring functional editing machinery were identified using a transient reporter for editing enrichment (XMAS-TREE) and enriched by dual fluorescence-activated cell sorting. **b**, Wild-type (c.520C) allele frequency in parental (*TCF4*^*+/R174X*^; gray) and base-edited (*TCF4*^*BE*^; yellow) PTHS NPCs following editing enrichment, showing partial restoration of the *TCF4* open reading frame. *n*=6 per genotype. **c**, Representative chromatograms and nucleotide frequency estimates in the protospacer (PS) sequence that was targeted for editing. Mutation site (antisense to the editing site) is highlighted in orange. Potential off-target site (c.512A>G) is highlighted in purple. **d and e**, Representative images (d) and quantitation (e) of full-length TCF4 (TCF4-B) protein abundance in parental and edited PTHS NPCs. *n*=5 per genotype. **f**, Longitudinal qRT-PCR of *ASCL1* expression during *in vitro* differentiation of parental and edited PTHS NPCs into LGE progenitors. *n*=8 per cell line per time point. **g**, Quantitation of EdU incorporation in *in vitro*-derived parental and edited PTHS LGE progenitors. Data are represented as percentage of total nuclei per visual field that are EdU^+^. *n*=6 visual fields per group (19,074 nuclei for *TCF4*^*+/R174X*^, 14,097 nuclei for *TCF4*^*BE*^). **h**, Representative RNAscope images of mature MSN-like neuronal cultures following terminal differentiation of parental and edited PTHS NPCs. Arrowheads indicate *DRD1*^*+*^ (magenta) and *DRD2*^*+*^ (cyan) nuclei. Scale bars: 25 μm. DAR: DA receptor. **i**, Quantitation of MSN subtypes represented in (h). Data are represented as percentage of *PPP1R1B*^*+*^ nuclei per visual field that are either *DRD1*^*+*^ or *DRD2*^*+*^. *n*=8 visual fields (2,682 nuclei) for *TCF4*^*+/R174X*^, 6 visual fields (1,161 nuclei) for *TCF4*^*BE*^. **j**, Schematic summarizing the effects of TCF4 loss on progenitor stability and MSN specification in the developing striatum. TCF4 destabilizes basal progenitor identity *via* transcriptional and phenotypic suppression of pluripotency and potentiation of gene expression programs that promote MSN subtype specification, compartmentalization, and physiologic maturation. Conversely, loss of TCF4 results in aberrant stabilization of BP identity accompanied by disrupted neurogenesis and specification of molecularly and anatomically defined MSN subtypes. These changes are likely induced combinatorially through a host of TCF4 transcriptional targets, including MSN lineage-defining TFs. In (b), (e), (f), (g), and (i), \**p* < 0.05, \*\**p* < 0.01, \*\*\**p* < 0.001, \*\*\*\**p* < 0.0001, two-sided Mann-Whitney *U* test (panels b, e, and g), two-way ANOVA with Holm-šídák correction (panel f), or Poisson generalized linear model (panel i).

Leveraging this system, we implemented our *in vitro* neurogenesis protocol to examine the relationship between *TCF4* mutation status and MSN development. During BP morphogenesis, we saw robust *ASCL1* upregulation that was reduced by *TCF4* editing (**Fig. 7f**). Notably, *ASCL1* expression was elevated in mutant iPSCs prior to commencing *in vitro* differentiation, suggesting that *ASCL1* is a transcriptional target of TCF4 in stem/progenitor cells that have not yet undergone neural lineage specification. Moreover, we saw that *ASCL1* expression, while still elevated above baseline, was reduced at the midpoint of BP induction (DIV7) compared to early induction (DIV3), which may reflect suboptimal neural differentiation efficiency of this iPSC line^91,92^ or some degree of spontaneous de-differentiation^93^. In addition to the effects of *TCF4* editing on BP marker expression, we observed an editing-dependent decrease in self-renewal (**Fig. 7g**), consistent with LOF-driven expansion of highly proliferative BPs (**Fig. 4-5**). Despite potential inefficiency during the BP induction phase, we successfully generated MSN-like neurons that expressed D1 and D2 receptors at terminal differentiation. At this stage, we saw dramatic mutation-associated skewing toward a D2-dominant distribution, which was partially normalized by corrective editing (**Fig. 7h-i**). By utilizing a genetically orthogonal approach, these results further reinforce a mechanism whereby TCF4 coordinates MSN lineage-specific progenitor maintenance and neuronal specification. In addition, they provide the first evidence of potential MSN neurogenic disruptions as a component of PTHS pathogenesis.

## DISCUSSION

Our study reveals a previously unappreciated role for TCF4 in promoting the differentiation of a subpopulation of striatal intermediate progenitors into D1-MSNs. When TCF4 function is disrupted, as it is in PTHS and several other developmentally influenced neuropsychiatric conditions, these progenitors aberrantly expand and fail to differentiate, resulting in persistence of this population and relative underrepresentation of D1- compared to D2-MSNs (**Fig. 7j**). In contrast to the adult striatum, in which TCF4 expression has been reported to be low and primarily restricted to interneurons and glia, we found that TCF4 is robustly expressed by MSN progenitors during development (**Fig. 1**), in line with previous observations that striatal TCF4 expression is developmentally regulated across species including in a subpopulation of “medium-sized cells” in non-human primates^94^. These progenitor populations in the LGE are governed by the activity of lineage-defining TFs, which dictate the spatiotemporal domains over which progenitors originate, self-renew, and give rise to terminally differentiated cell types^95^. In the LGE, TCF4 expression overlaps, both spatially and temporally, with the lineage-defining TFs ASCL1 and DLX2 (**Fig. 1**), which generalizes previous observations of TCF4 expression in the VZ and SVZ during early neurogenesis^41^. Likewise, TCF4 expression is highest in progenitors that are selectively marked by these TFs (**Fig. 1**) and is comparable to other neurogenic structures in which TCF4 is developmentally essential. In these structures, including the MGE^72^ and rhombic lip^38^, TCF4 exerts its regulatory function through interactions with lineage-defining TFs in resident progenitors. Thus, our findings posit a mechanistic link between TCF4 and TFs like ASCL1 and DLX2 that define MSNs and their progenitors in the LGE.

To regulate gene expression, TCF4 minimally requires dimerization with itself or another bHLH family member in order to bind E-box motifs within target regulatory regions. These homo- and heterodimers may be transcriptionally activating or repressive, depending on the cognate binding partner^96^. In turn, TCF4-bHLH dimers recruit a suite of non-bHLH co-activator and co-repressor proteins whose identities are determined by, among other things, tissue type, cell state, and developmental cues^97,98^. Indeed, we observed both activation and repression in our transcriptomic profiling (**Fig. 2**), suggesting that TCF4 engages multiple binding partners in the developing striatum. Moreover, alternative splicing and promoter usage yield at least 18 distinct TCF4 isoforms^52^, which exhibit differential expression patterns across neurodevelopment^99^ and harbor unique co-regulator recruitment capacities^100^. At the target level, E-box motifs are degenerate and dispersed widely throughout the genome, making TCF4 binding additionally dependent on locus-specific accessibility^101^ and the affinity of TCF4-bHLH dimers for particular motifs^102^. The collective modularity of this system enables TCF4 to dynamically coordinate transcriptional networks in a manner that is both spatiotemporally precise and highly adaptive to changing developmental contexts.

Advances in quantitative mapping of protein-DNA and protein-protein interactions, particularly those that are spatially- and cell type-resolved, will facilitate genome- and proteome-wide exploration of these dynamics during striatal neurogenesis, and more broadly throughout the developing brain.

TCF4 acts as a key regulator in progenitors occupying both neuronal^36,103^ and glial^34,79^ lineages. In line with this, altered progenitor specification has been observed in experimental models of PTHS^82^, ASD^104^, and SCZ^105^. For example, TCF4 alterations *in utero* impair cortical progenitor differentiation and migration, resulting in an overabundance of immature neurons exhibiting disordered lamination^36,67^. Along the same lines, diminished TCF4 transcriptional activity preferentially disrupts the expression of SCZ-associated genes in cortical progenitors compared to their mature neuronal derivatives^106^. Similarly, TCF4 is critical for oligodendrocyte precursor differentiation into myelinating oligodendrocytes, such that TCF4 LOF induces widespread myelination defects accompanied by dysregulation of myelin-related gene expression programs^34,79^. Our findings assert TCF4 as a driver of progenitor fate specification in the striatum through parallel transcriptional networks that suppress pluripotency and proliferation and initiate neuronal differentiation (**Fig. 2**). Although there is evidence that these processes may be functionally conserved between the striatum and other brain regions^36,49^, frequent use of global TCF4 LOF models has limited the dissection of region- and cell type-specific contributions to these phenotypes. Our work begins to circumvent this limitation by examining TCF4 function in an isolated, experimentally-derived neuronal lineage (**Fig. 3**) and probing for its derivatives *in vivo* in a region-specific manner (**Fig. 4, 6**). It should be noted, however, that our findings do not rule out the possibility of multi-lineage dysfunction. Leveraging cell type-specific genetic manipulations will enable systematic characterization of TCF4-driven transcriptional networks across cellular and developmental states and reveal crucial insights into the mechanisms connecting dysfunction of specific states to the emergence of neurodevelopmental pathology.

While the dynamics mediating striatal progenitor diversification have been examined^12,13^, less is known about the features of these cells that determine MSN subtype identity. More generally, the degree of molecular and functional heterogeneity that exists among progenitors and MSNs across development remains unclear. Our results indicate that TCF4 serves as a proneural factor within a highly proliferative subpopulation of *ASCL1*^*+*^/*DLX2*^*+*^ BPs (**Fig. 4,5**) that engenders up to 60% of D1-MSNs (**Fig. 6,7**). Intriguingly, TCF4 appears to be of particular importance for the specification of striosomal MSNs (**Fig. 6**). Canonically, striosomes are populated by AP-derived MSNs during early neurogenesis, while matrix MSNs arise from BPs during mid-to-late neurogenesis^16^. By tying altered BP specification to striosomal maldevelopment, our findings suggest a finer granularity in this developmental hierarchy, such that MSN lineages may be defined combinatorially along spatial, molecular, temporal, and functional axes. These observations highlight the need for additional classifiers, such as proliferative capacity (**Fig. 5**), that can distinguish ostensibly similar progenitor pools. Other traits, such as morphology^107^ and migratory capacity^108^, can further refine these distinctions to precisely construct developmental trajectories between progenitor subtypes and their neuronal derivatives as they mature and integrate into neural circuits.

The establishment and potentiation of neural circuits in response to developmental cues require coordination across chemically and functionally diverse neurotransmitter systems. Conversely, dysfunction of these systems drives the pathophysiology of many NDDs, giving rise to the neurobehavioral manifestations that define these conditions. In preclinical models of PTHS, for instance, altered glutamatergic and GABAergic synapse formation^36^, transmission^33^, and plasticity^35^ augment defective neurogenesis in the cortex and hippocampus. In turn, these neurotransmitter systems contribute to behavioral deficits related to locomotion, goal-directed action, and learning and memory^35,51^, processes that are heavily influenced by striatal DA signaling^109^. Similar deficits are observed in neuropsychiatric disorders, such as ASD and SCZ, that are characterized by disruptions in striatal DA dynamics^31,32^. Our findings provide a potential mechanistic basis for these disruptions through the actions of TCF4 in regulating the cellular landscape of striatal DA responsiveness (**Fig. 6,7**). Balancing D1- with D2-mediated DA responses is critical for executing and refining striatally-mediated behaviors. For example, D1 and D2 signaling mediate distinct aspects of reward learning^110,111^. This extends to social reward processing and social avoidance, the latter of which is heightened in ASD models *via* disproportionate D2 potentiation^112^. Furthermore, D1 inhibition dramatically impairs motor learning, coordination, and action selection^113,114^, as frequently seen in a number of NDDs. Other common NDD-associated behaviors, such as stereotypy and cognitive rigidity, may be similarly driven by an altered DA response landscape, albeit one that is D1-biased^115^. These competing observations may reflect changes that occur at distinct stages of development or shifts in DA transmission that are dependent on DA release^116^ or receptor density^117^ rather than the number of cells expressing each receptor.

MSNs serve as substrates for receiving and integrating the convergent inputs to the striatum. These primarily consist of (1) glutamatergic projections from sensorimotor, limbic, and associative cortical and subcortical structures^118^; and (2) DAergic projections from the midbrain ventral tegmental area and substantia nigra^119^. These inputs exhibit distinct connectivity patterns between MSN subtypes defined by DA receptor expression^120^ and striosome-matrix compartment identity^10^. In turn, imbalances in MSN subtype specification, which are pronounced in our TCF4 LOF models (**Fig. 6,7**), may disrupt this precise input topography and the functional mappings embedded within it. In addition to input diversity, molecularly^121^ and spatially^122^ defined MSN subtypes possess diverse electrophysiologic properties. These properties are dictated, in part, by subtype-specific expression of neurotransmitter receptors^123^ and ion channels^124,125^ that collectively determine baseline and stimulus-evoked MSN excitability. Importantly, we revealed a number of these electrophysiological effectors as transcriptional targets of TCF4 in the striatum, including ionotropic and metabotropic glutamate receptor subunits and voltage-gated (K_v_) and inward-rectifier (K_ir_) potassium channels (**Fig. 2** and **Table S2**). On top of its functions within the striatum, TCF4 regulates the development of other key components of the striatal DAergic circuitry, namely mesencephalic DA neurons. In particular, the midbrain houses anatomically, developmentally, and neurochemically defined DA neuron subtypes^126^, and deletion of TCF4 yields global and subtype-specific DA neuron deficits^127^. These changes could have a bipartite effect on DA transmission by impacting both the number and type of DAergic projections, which may, in turn, induce specific behavioral aberrations based on their unique projection domains within the striatum^119^. Moreover, altered DA neuron development may feed forward onto MSNs, as DA promotes subtype-specific MSN maturation during a critical period^128,129^. Thus, by simultaneously influencing input and output neuron development, TCF4 may operate as a master regulator of DAergic circuit dynamics in the striatum.

In this study, we sought to employ experimental systems that directly reflect human embryogenesis (**Fig. 1**) or recapitulate neurodevelopmental trajectories that unfold in the human striatum (**Fig. 3**). These included pluripotent stem cells derived from an individual harboring a disease-causing *TCF4* mutation on a *bona fide* disease-associated genetic background (**Fig. 7**). The consistency of our findings using this model provides proof of principle for a cause-and-effect relationship linking pathogenic *TCF4* mutation to aberrant MSN development. However, it must be noted that PTHS and other TCF4-associated pathologies are highly genetically heterogeneous, encompassing single-nucleotide substitutions in the open reading frame, splice site alterations, large deletions, and noncoding changes within putative regulatory regions^88,130^. This study does not represent a comprehensive examination of the TCF4 variant landscape, and future studies will be critical to assessing the effects of individual variants on striatal progenitor dynamics and MSN specification. Nevertheless, we believe the MSN subtype bias revealed in this study points to an important developmental vulnerability that warrants further exploration for its therapeutic potential in TCF4-driven neuropsychiatric disease. Indeed, DA-modulating drugs currently serve as mainstays of treatment for SCZ, primarily *via* inverse or partial agonism of D2-like receptor subfamily members^131^. These agents may also ameliorate specific behavioral symptoms in PTHS^132^ and idiopathic ASDs^133^, though the dependence of these effects on D2 *versus* other neurotransmitter signaling has not been resolved. To this end, optimizing the selectivity of these drugs for specific receptors, cell types, and circuits remains a valuable area of investigation.

More generally, the identification of novel therapeutic targets for overcoming TCF4 deficiency can be facilitated by mining TCF4 transcriptomic signatures. Candidate targets may be broad transcriptional or epigenetic effectors, such as histone-modifying enzymes^35,134^, that orchestrate the regulatory functions of TCF4, or they may participate in more narrowly defined cellular processes downstream of TCF4. For example, gene expression profiling of PTHS models has consistently found dysregulation of genes involved in synaptic transmission and neuronal excitability^35,53^, consistent with our findings in the striatum (**Fig. 2**). Extending this discovery-based approach across brain regions and preclinical models can highlight conserved neurodevelopmental pathways mediated by TCF4, particularly those, like Hedgehog and Wnt (**Fig. 2**), that govern developmental plasticity^54^. To assess the therapeutic utility of such targets, it is essential to consider their spatiotemporal specificity, especially during key periods of brain maturation such as early childhood and adolescence. Because PTHS and other TCF4-associated conditions commonly present during these periods^135^, targeting their constituent developmental processes may serve as an efficacious approach for long-term remediation. Along these lines, both genetic restoration^51,136^ and epigenetic modulation^35^ have shown promise in reversing TCF4-dependent molecular and behavioral changes when administered during the early postnatal period or a period encompassing late adolescence and early adulthood. Because the striatum displays evidence of neurogenesis and neuroplasticity from early life^137,138^ into adolescence and adulthood^139,140^, interventions that target these processes hold substantial promise as disease-modifying therapies for conditions driven by TCF4 dysfunction in the striatum.

## METHODS

### Animals

#### Statement on ethical care and use of animals

All experiments and procedures involving animal subjects, including euthanasia, were approved by, and performed in accordance with, the Institutional Animal Care and Use Committee (IACUC) at the University of Alabama at Birmingham and the University of North Carolina at Chapel Hill.

#### Mice

Male *Tcf4*^+/LSL^ mice^51^ were mated with C57BL/6J females (Jackson Laboratories) to yield *Tcf4*^+/LSL^ and wild-type littermates. *Tcf4*^+/LSL^ mice were maintained on a C57BL/6J background and housed in an AAALAC-approved facility on a 12 h:12 h light:dark cycle with *ad libitum* food and water access. Brains from litter-matched E18.5 embryos were rapidly dissected, snap-frozen in a dry ice-ethanol bath, and immediately stored at −80°C. Sex and genotype were confirmed via polymerase chain reaction (PCR) of genomic DNA using the primers listed in Table S5. Both males and females were utilized for RNAseq and RNAscope experiments.

### Cell culture

All cells were grown at 37°C in a humidified incubator supplemented with 5% CO_2_.

#### Human genetically immortalized neural progenitor cells (NPCs)

The human NPC line ReNcell VM (Millipore Sigma, cat. # SCC008; RRID: CVCL_E921) was originally derived from the ventral mesencephalon of a 10-week gestation euploid (46, XY) fetus, in accordance with applicable ethical and legal guidelines, and immortalized by retroviral transduction with the *v-myc* oncogene^70^. Ploidy and chromosomal sex were confirmed by karyotype. Cells were grown on cell culture plates coated with laminin (10 μg/mL) (Millipore Sigma, cat. # L2020) in ReNcell NSC Maintenance Media (Millipore Sigma, cat. # SCM005) supplemented with recombinant human epidermal growth factor (EGF; 20 ng/mL) (STEMCELL Technologies, cat. # 78006), recombinant human basic fibroblast growth factor (bFGF; 20 ng/mL) (STEMCELL Technologies, cat. # 78003), and penicillin-streptomycin (Fisher Scientific, cat. # 15-140-122). Cells were passaged every 3-4 d at 85-90% confluency using StemPro Accutase Cell Dissociation Reagent (Gibco, cat. # A1110501) and were replaced after no more than 10 passages.

#### Patient-derived induced pluripotent stem cells (iPSCs)

PTHS patient-derived iPSCs were obtained from the Coriell Institute for Medical Research (cat. # GM27270). iPSCs were originally derived from fibroblasts obtained *via* skin biopsy from a clinically affected 11-year-old euploid (46, XY) proband harboring a heterozygous *TCF4* nonsense mutation (c.520C>T, p.R174X). Fibroblasts were reprogrammed using the CytoTune-iPS Sendai Reprogramming Kit. Proband identity was confirmed using G-banding and short tandem repeat (STR) profiling. Assessment of stemness and differentiation potential were carried out using alkaline phosphatase staining, stage-specific embryonic antigen-4 (SSEA-4) immunostaining, and tri-lineage marker expression following differentiation by embryoid body formation. For maintenance culture, 6-well cell culture plates were coated at 37°C for 1 h with Geltrex hESC-Qualified Reduced Growth Factor Basement Membrane (0.1 mg/mL) (Thermo Fisher Scientific, cat. # A1413301) suspended in DMEM/F-12 (Thermo Fisher Scientific, cat. # 11320033). Cells were cultured in mTeSR Plus (STEMCELL Technologies, cat. # 100-0276) supplemented with penicillin-streptomycin, with 90% media changes occurring daily. iPSC colonies were liberated from the matrix using ReLeSR (STEMCELL Technologies, cat. # 100-0483), collected in fresh mTeSR Plus, and subjected to gentle mechanical disruption with a serological pipette before being re-seeded on new Geltrex-coated plates. Cells were passaged every 5-7 d at 70-80% confluency or when colonies began to exhibit signs of spontaneous differentiation. On the day of passaging, media was supplemented with the Rho kinase (ROCK) inhibitor Y-27632 (10 μM) (STEMCELL Technologies, cat. # 72304), which was washed off within 24 h.

#### Differentiation of human iPSCs into NPCs

NPCs were generated from PTHS iPSCs using the STEMdiff Neural System (STEMCELL Technologies) according to the manufacturer’s instructions, with slight modification. Briefly, single iPSCs were obtained using Gentle Cell Dissociation Reagent (cat. # 100-0485), collected by centrifugation at 300*g* for 5 min, and resuspended in STEMdiff Neural Induction Medium (cat. # 08581) supplemented with STEMdiff SMADi Neural Induction Supplement (*i*.*e*., complete Neural Induction Medium) and Y-27632 (10 μM). Cells were seeded at a density of 2.5×10^5^/cm^2^ on Geltrex-coated plates. Media was replaced daily with fresh complete Neural Induction Medium until *in vitro* day (DIV) 7. On DIV7, cells were passaged using Accutase, collected in DMEM/F-12 (Thermo Fisher Scientific, cat. # 11320033), and reseeded onto Geltrex-coated plates at a density of 1.5×10^5^/cm^2^ in complete Neural Induction Medium. Media was replaced daily until DIV14. On DIV14, cells were passaged as above and seeded onto Geltrex-coated plates in STEMdiff Neural Progenitor Medium (STEMdiff Neural Progenitor Basal Medium (cat. #05834) with STEMdiff Neural Progenitor Supplement A (cat. # 05836) and B (cat. # 05837)). Cells were maintained in Neural Progenitor Medium and passaged once they reached 85-90% confluency.

#### Differentiation of human NPCs into LGE progenitors and MSN-like neurons

Differentiation of NPCs into striatal progenitors and neurons was adapted from^68,69^. NPCs were seeded onto cell culture plates coated with poly-L-lysine (50 μg/mL) (Millipore Sigma, cat. # P4707) supplemented with laminin (20 μg/mL) and grown overnight in ReNcell NSC Maintenance Media supplemented with EGF, bFGF, and Y-27632. Regional patterning and specification of LGE progenitors commenced at DIV1 as follows:

##### DIV1-3

ReNcell NSC Maintenance Media + recombinant human Sonic hedgehog (SHH, 25 ng/mL) (STEMCELL Technologies, cat. # 78065) + recombinant human DKK-1 (100 ng/ mL) (PeproTech, cat. # 120-30)

##### DIV3-7

ReNcell NSC Maintenance Media + SHH + DKK-1 + human recombinant Activin A (25 ng/mL) (STEMCELL Technologies, cat. # 78001)

##### DIV7-14

ReNcell NSC Maintenance Media + SHH + Activin A

Beginning at DIV14, neuronal differentiation and maturation were carried out as follows:

##### DIV14-35

DMEM/F-12 + B27 (1×) + L-glutamine (2 mM) + BDNF (20 ng/ mL) (PeproTech; 450-02-10UG) + human recombinant glial-derived neurotrophic factor (GDNF; 20 ng/mL) (STEMCELL Technologies, cat. # 78058) + dibutyryl-cAMP (db-cAMP; 50 μM) (STEMCELL Technologies, cat. # 73882) + L-(+)-ascorbic acid (200 μM) (Fisher Scientific, cat. # AAA1561318)

##### DIV35-42

DMEM/F-12 + B27 + L-glutamine + BDNF + GDNF + db-cAMP + ascorbic acid + DAPT (γ-secretase/Notch inhibitor; 5 μM) (Selleck Chemicals, cat. # S2215)

##### DIV42+

DMEM/F-12 + B27 + L-glutamine + BDNF

All media were further supplemented with penicillin-streptomycin. Half-media changes were performed every 2-3 d. Differentiation was extended to DIV50-56, with visual microscopic inspection preceding each media change to confirm cell survival and morphological maturation.

#### Differentiation of human NPCs into astrocytes

Differentiation of NPCs into astrocytes was carried out as previously described^141^. NPCs were seeded onto cell culture plates coated with poly-L-lysine supplemented with laminin (20 μg/mL) and grown overnight in ReNcell NSC Maintenance Media supplemented with EGF, bFGF, and Y-27632. Astrocyte differentiation commenced the next day (DIV1) by performing a full media change into DMEM/F-12 supplemented with N-2 Supplement (1X) (Thermo Fisher Scientific, cat. # 17502048), GlutaMAX (1X) (Thermo Fisher Scientific, cat. # 35050061), recombinant human ciliary neurotrophic factor (CNTF; 20 ng/mL) (STEMCELL Technologies, cat. # 78010), recombinant human bone morphogenetic protein 4 (BMP4; 10 ng/mL) (PeproTech, cat. # 120-05), and penicillin-streptomycin. Beginning on DIV3, half-media changes were performed every 2-3 d until DIV14.

### CRISPR/dCas9 and sgRNA plasmid design and construction

A lentivirus-compatible dCas9-KRAB-MeCP2 (Addgene # 155365) plasmid for CRISPRi was synthesized by our laboratory, as described previously^75^. The dCas9 effector is under the control of the human synapsin 1 (hSYN) promoter to drive expression in cells of the neuronal lineage. CRISPR RNA (crRNA) oligonucleotides targeting exon 18 (chr18:55,232,605-55,232,624) in human *TCF4* were designed with CHOPCHOP (v3; https://chopchop.cgu.uib.no)^142^ and screened for predicted off-targets with Cas-OFFinder (http://www.rgenome.net/cas-offinder/)^143^ using the hg38 genome assembly (mismatch number = 3, RNA bulge size = 2, DNA bulge size = 2). Exon 18 was chosen in lieu of the promoter because it is the most 5′ exon that encodes the bHLH domain (exons 18-20), which is conserved between all *TCF4* mRNA isoforms and essential for their DNA binding and dimerization capacities. Moreover, this crRNA targets the coding (non-template) strand of the *TCF4* open reading frame, which has been shown to repress gene expression much more effectively than crRNAs targeting the template strand by blocking transcription elongation^144^. crRNA oligos were annealed, phosphorylated using T4 polynucleotide kinase (New England Biolabs, cat. # M0201) and ligated into a single guide RNA (sgRNA) scaffold plasmid (Addgene # 114199) that had been digested with BpiI (Thermo Fisher Scientific, cat. # FD1014) and dephosphorylated using calf intestinal alkaline phosphatase (CIP) (New England Biolabs, cat. # M0525). Plasmids were verified by long-read sequencing using Plasmidsaurus (https://www.plasmidsaurus.com/). An sgRNA for the bacterial *lacZ* gene, which is not present in the human or mouse genomes, was used as a non-targeting control. A list of sgRNA sequences is provided in Table S5.

### Base editing of *TCF4* pathogenic mutation

Partial correction of a pathogenic *TCF4* point mutation (c.520C>T) in PTHS patient-derived NPCs was carried out *via* antisense adenine base editing (*i*.*e*., A-to-G editing on the reverse strand) using the adenine base editor NG-ABEmax, which was a gift from David Liu (Addgene plasmid # 124163; http://n2t.net/addgene:124163; RRID: Addgene_124163)^145^. This enzyme was developed from a *Streptococcus pyogenes* (Sp) Cas9 variant, SpCas9-NG^146^, that possesses an expanded target range through recognition of the protospacer-adjacent motif (PAM) sequence NGN. To enrich for cells harboring functional base editing machinery, we employed the transient reporter for editing enrichment, XMAS-TREE^90^. XMAS-TREE is a two-plasmid system: (1) pEF-XMAS-1xStop (Addgene plasmid # 164411; http://n2t.net/addgene:164411; RRID: Addgene_164411) that contains mCherry and GFP open reading frames separated by a stop codon (TGA), allowing for translational readthrough and GFP expression after A-to-G conversion; and (2) pDT-sgRNA-XMAS-1x (Addgene plasmid # 164413; http://n2t.net/addgene:164413; RRID: Addgene_164413) that expresses sgRNAs specific to the XMAS fluorescent reporter [sg(XMAS)] as well as a genomic target site of interest. sgRNA oligonucleotides designed to target antisense to the *TCF4* mutation site were inserted into pDT-sgRNA-XMAS-1x as described above. sgRNA sequences are included in Table S5. NPCs (5×10^5^ cells/well in 6-well plates) were co-transfected with NG-ABEmax and XMAS-TREE plasmids using Lipofectamine Stem Transfection Reagent (Thermo Fisher Scientific, cat. # STEM00001) according to the manufacturer’s instructions. GFP and mCherry fluorescence were monitored every 24 h for 3 d using an EVOS M5000 Imaging System (ThermoFisher Scientific, cat. # AMF5000). On day 3, cells were harvested using Accutase and resuspended in fluorescence-activated cell sorting (FACS) buffer [1X phosphate-buffered saline (PBS; pH 7.4), 0.5% bovine serum albumin (BSA)]. mCherry^+^/GFP^+^ cells were collected using a BD FACSAria cell sorter and replated on a Geltrex-coated 24-well plate until >80% confluent. Editing was confirmed by Sanger sequencing of ~500-bp PCR amplicons centered on the edit site that were amplified using the primers listed in Table S5. On- and off-target editing frequency were estimated from sequencing chromatograms using EditR^147^, with sequences filtered based on the estimated noise distribution for each reaction (average noise ≤10%).

### Lentivirus production and transduction

Lentiviruses were produced in a sterile environment under BSL-2 conditions. HEK293T cells were transfected with dCas9-KRAB-MeCP2 or sgRNA plasmids in combination with the psPAX2 (Addgene # 12260) packaging and pCMV-VSV-G (Addgene # 8454) envelope plasmids using FuGene HD (Promega, cat. # E2311) according to the manufacturer’s instructions. DNA was incubated with FuGene in Opti-MEM (Thermo Fisher Scientific, cat. # 31985070) for 25 min before being added to HEK293T cells in DMEM (Fisher Scientific, cat. # 11-995-081) supplemented with 10% fetal bovine serum (Omega Scientific, cat. # FB-11) and penicillin-streptomycin. After 48 h, supernatant was collected and centrifuged at 2300*g* for 5 min at 4°C to remove large cellular debris. Viruses were concentrated in Lenti-X Concentrator (Takara Bio, cat. # 631232) for 24 h and resuspended in sterile PBS. All cells were co-transduced with dCas9 effector and sgRNA lentiviruses overnight (~16 h) and washed the following morning to remove residual virus. sgRNA plasmids contain an mCherry open reading frame under the control of the EF-1α promoter, which was used for visual confirmation of transduction.

### Bulk RNA sequencing

#### RNA isolation and quality control

For E18.5 wild-type and *Tcf4*^+/LSL^ mice, brains were hemisected along the midline, and the central subpallium was microdissected bilaterally and pooled for each animal. All tissue processing took place on dry ice in a UV-sterilized laminar flow hood. Tissue was disrupted and homogenized in QIAGEN Buffer RLT supplemented with β-mercaptoethanol using a motorized homogenizer and RNase-free pestle. Total RNA was extracted from tissue homogenates using the RNeasy Mini Kit (QIAGEN, cat. # 74106) according to the manufacturer’s instructions. Regional specificity was confirmed by comparing expression of the striatal markers *Isl1* and *Foxp1* and the cortical marker *Neurod6* between subpallial isolates and microdissected cortical tissue. RNA yield and integrity were quantified using an Agilent 2100 Bioanalyzer calibrated according to the manufacturer’s specifications. All samples used for sequencing had an RNA integrity number (RIN) >9.0.

#### Library preparation and sequencing, post hoc quality control, and sequence alignment

RNA samples were poly(A)-enriched using the NEBNext Poly(A) mRNA Magnetic Isolation Module (New England Biolabs, cat. # E7490) according to the manufacturer’s instructions. Sequencing libraries were synthesized using the NEBNext Ultra II Directional RNA Library Prep Kit (New England Biolabs, cat. #E7760) according to the manufacturer’s instructions. 100-bp paired-end sequencing was performed on an Illumina NextSeq 500 instrument. FASTQ files were analyzed using a custom bioinformatics pipeline built with Snakemake (v6.1.0)^148^. Briefly, read quality was assessed using FastQC before and after trimming of sequencing adapters and low-quality bases with Trim Galore (v0.6.7)^149^. Splice-aware alignment to the *Mus musculus* GRCm39 (mm39) reference assembly using the associated Ensembl gene transfer format (GTF) file (version 112) was performed with STAR (v2.7.9a)^150^. Binary alignment map (BAM) index files were generated with SAMtools (v1.13)^151^. Gene-level counts were tallied using the `featureCounts` function within the `Rsubread` package (v2.6.1)^152^ in R (v4.2.0). QC metrics were collected and reviewed with MultiQC (v1.11)^153^. All samples had >50M total reads, >90% uniquely mapped reads, and per-sequence quality (Phred) scores >35.

#### Identification of differentially expressed genes (DEGs)

Differential expression testing was conducted using `DESeq2` (v1.36.0)^154^ in R. Covariates in the model design included genotype (WT or *Tcf4*^*+/LSL*^), sex (male or female), and litter. Transcriptomic similarity between samples was visualized using principal component analysis (PCA), resulting in the exclusion of one sample (*Tcf4*^*+/LSL*^ male) from differential expression testing. Thus, the final sample sizes were *n* = 6 (M/F = 3/3) for WT and *n* = 5 (M/F = 2/3) for *Tcf4*^*+/LSL*^. False discovery rate (FDR) was calculated using the Benjamini–Hochberg procedure on *p*-values obtained using a Wald test. Genes with FDR<0.05 were designated as DEGs.

#### Gene ontology (GO)/Human Phenotype Ontology (HPO) analysis

GO Biological Process terms that were enriched among DEGs were identified by first stratifying DEGs into those that were upregulated (log_2_FoldChange>0) or downregulated (log_2_FoldChange<0). Ensembl gene IDs were input into gProfiler (https://biit.cs.ut.ee/gprofiler/gost)^155^ with a custom statistical domain scope containing all expressed genes (sum of counts>0) detected by RNAseq. FDR was calculated using the Benjamini–Hochberg procedure on *p*-values obtained using a one-sided Fisher’s exact test. HPO terms were similarly identified using all DEGs. Dot plots were generated using `ggplot2` (v3.4.4) in R. A full list of enriched ontologies is included in Table S3.

#### TF motif enrichment

Examination of enriched TF motifs among DEGs was carried out using the `findMotifs.pl` function in HOMER (v4.11.1)^156^. Due to the high background frequency and degeneracy of E-box sequences (as represented by multiple bHLH motifs in HOMER)^102^, the promoter region was defined as 1 kb upstream of the transcription start sites (TSS; *i*.*e*., `-start 1000`). Motif enrichment was calculated as the percent difference between target (*i*.*e*., DEG promoter) and background sequences containing a given motif. *p-*value and FDR were calculated as previously described. Consistent with the HOMER source publication, an FDR cutoff of 0.1 was applied. In Figure 2d, only bHLH motifs below this threshold are shown.

#### Generalized gene-set analysis of disease-associated single-nucleotide polymorphisms (SNPs)

Genetic association between DEGs and the TCF4-linked neuropsychiatric conditions ASD^61^, SCZ^62^, BPD^63^, MDD^64^, and PTSD^65^ was interrogated using the <u>M</u>ulti-marker <u>A</u>nalysis of <u>G</u>eno<u>M</u>ic <u>A</u>nnotation (MAGMA) tool (v1.10)^60^. Heart failure (HF)^157^ was included as a CNS-extrinsic control that has not been previously associated with TCF4 genetic variation. For each genome-wide association study, SNPs obtained from summary statistics were mapped to gene coordinates from the *Homo sapiens* GRCh37 (hg19) assembly, consistent with the source publications, using a sliding window ranging from ±10 to 100 kb. ±50 kb was empirically determined to be the optimal window for annotating SNPs to their putative genes. Following SNP annotation, gene analysis was performed using SNP *p*-values by constructing a SNP-wise Mean model that is sensitive to multi-marker additive effects and linkage disequilibrium (LD) between SNPs. LD was determined using reference genotypes from the 1000 Genomes Project (https://cncr.nl/research/magma/). Finally, competitive gene-set analysis was performed to test whether DEGs exhibited greater association with each clinical phenotype than non-DEGs. DEGs were split into upregulated and downregulated gene sets, and analysis was conditioned on gene size, per-gene SNP density (to account for relative LD between SNPs in a given gene), and minor allele content (to correct for potential power loss with very rare SNPs). Significance values for each gene set × phenotype interaction were obtained from MAGMA nominal *p*-values by applying a Bonferroni correction for the number of gene sets analyzed.

### Single-nucleus RNA sequencing

#### Data acquisition, processing, and quantification of cell type-specific gene expression

Processed data (as either Seurat or AnnData objects) from mouse striatum^42^, human fetal LGE^47^, and human striatal organoids^48^ were obtained *via* direct query to the investigators. All studies were carried out with appropriate institutional ethics committee approval. For all downstream analyses, cells from contaminating brain regions (*e*.*g*., cortex in human LGE) were excluded. Dimensionality reduction (*t*SNE and UMAP) was performed using the `DimPlot` function in Seurat (v4.3.0)^158^. Cell type-specific expression values for progenitor and MSN marker genes were curated using the `VlnPlot` function in Seurat.

#### Proliferation index (PI) calculation

PI was derived from a cohort of genes that are (1) members of the “Cell Cycle, Mitotic” Reactome pathway (https://reactome.org/content/detail/R-HSA-69278) and (2) differentially expressed in our bulk RNAseq dataset (see Table S6 for list of genes). Cell-specific PI values were calculated using `UCell` (v2.0.1)^159^, an R package that quantifies gene signature scores in single cells based on the Mann-Whitney *U* statistic, which is robust to dataset size and heterogeneity. PI values were integrated into Seurat objects as metadata using the `AddModuleScore_UCell` function in UCell and visualized across cell types using the `VlnPlot` function in Seurat.

#### Gene regulatory network (GRN) construction

GRN construction was carried out using a modified version of the SCENIC (v1.3.1) pipeline^55^. Coexpression modules between TFs and candidate target genes were inferred using GENIE3^160^, using all expressed TFs across all cell types as the inference space. Genes were filtered out if they were expressed in <1% of cells. TF motif enrichment within these modules was assessed using RcisTarget (v1.18.2), using a 20-kb window centered on the TSS (*i*.*e*., `dbs=`“`10kb`”). This yielded regulons consisting of a TF and a set of target genes (1) whose expression was correlated with that of the TF and other members of the regulon, and (2) that could be directly bound by the TF in the neighborhood of their TSS. TCF4 regulon activity was scored across individual cells and projected onto the *t*SNE embedding using UCell as a nonparametric substitute for the AUCell algorithm built into SCENIC. Functional annotation of the TCF4 regulon was performed using the <u>D</u>atabase for <u>A</u>nnotation, <u>V</u>isualization and <u>I</u>ntegrated <u>D</u>iscovery (DAVID) (https://david.ncifcrf.gov/home.jsp)^161^. Regulon functional connectivity was visualized as a Circos plot using the `circlize` package (v0.4.15)^162^ in R.

#### Deconvolution of cell type proportions from bulk RNAseq

Cellular deconvolution of bulk RNAseq data was carried out using BayesPrism (v2.1)^78^. Mouse striatum or human striatal organoid snRNAseq datasets were used as prior information (“reference”) for Bayesian inference. Cell type (“`CellType`”) and cell state (“`CellType_Cluster`”) labels were extracted from reference metadata, and the reference was filtered to exclude cell types of uncertain purity (*e*.*g*., neural progenitors, eSPNs). Bulk RNAseq raw counts were filtered to exclude rDNA, mitochondrial, and sex chromosome genes as well as genes expressed in <1% of the smallest reference cluster. Deconvolution was run using default parameter values. Performance was tested using all expressed genes as well as cell type marker genes defined by the get.exp.stat function in BayesPrism, with similar results and computing times. Results obtained using all expressed genes are included in this study.

#### Reconstruction of developmental trajectories in human fetal LGE (pseudotime analysis)

Developmental trajectories of LGE cell lineages were computationally reconstructed using CellOracle (v0.18.0)^76^ in Python (v3.9.5). Only LGE cell types (AP, BP, pre-MSN, MSN; 79,106 cells) were included to minimize confounding by non-MSN lineages. The gene set used in this analysis contained 2,255 genes and included (1) the set of highly variable genes used for initial clustering and annotation of the dataset (see^47^ for details), (2) the set of TFs identified *via* SCENIC analysis, and (3) a custom set of TFs that are known to broadly define the MSN lineage or specify particular MSN subtypes. Pseudotime was calculated using the diffusion pseudotime (DPT) algorithm^163^, as implemented in CellOracle, using a single lineage class with AP1 set as the root cell type. Diffusion map coordinates were calculated using the `diffmap` function in scanpy (v1.10.1)^164^ with 30 nearest neighbors.

#### GRN refinement and network analysis

TF-specific GRNs identified by SCENIC were imported into CellOracle to construct a base GRN in which TFs defined nodes in a directed, unweighted graph with edges connecting them to their targets that were included in the input dataset. Such a network is robust to TF saturation and agnostic to potential regulatory feedback between TFs and targets, thus allowing for the emergence of differential connectivity (centrality) between nodes. The input gene expression matrix was then used to construct a regularized linear machine-learning model that predicts the expression of target genes based on expression of TFs to which they are connected in the base GRN. To improve computational performance, the dataset was randomly downsampled to 10,000 cells, and the data were smoothed using *k*-nearest neighbor (kNN) imputation with 100 nearest neighbors (more generally, the square root of the number of cells in the downsampled data)^165^ and 27 principal components (PCs). A linear model was constructed for each edge in the base GRN using ridge regression with bootstrap aggregation (bagging). Bagging improves estimation of the regression coefficient for each edge by sampling the input dataset uniformly with replacement to generate new training sets^166^. In this case, 200 bootstraps were used with a regularization (α) parameter of 10 to minimize overfitting. Edges were filtered using cutoffs for both edge strength (top 5000 edges) and statistical significance (nominal *p* = 0.001, which was then Bonferroni-corrected for the number of edges present in the GRN). Centrality metrics, including degree (indegree, outdegree, all), betweenness, and eigenvector, were calculated to reflect the connectedness of specific nodes (*i*.*e*., TFs of interest) in the GRN. Consistent with previous theoretical and experimental evidence ^167^, degree centrality was the most biologically representative metric for this dataset based on the magnitude of centrality for lineage-defining TFs and the correlation strength of highly connected TFs across cell types of varying developmental relatedness. To account for differences in network size between TFs, degree centrality values were normalized to the maximum possible degree of a graph composed of an equal number of nodes (*i*.*e*., *N*-1 for *N* nodes).

#### In silico perturbation of TCF4 network activity

To simulate TCF4 heterozygous LOF, mean and median TCF4 expression were calculated from the imputed counts matrix across all cells. In this case, because the median expression was greater than the mean (*i*.*e*., negative skew), the median was used to represent baseline expression because it is more robust to outliers. A range of signal propagation numbers was tested, and the lowest number at which the *L*^*1*^ norm of the perturbation vector, ΔX, became asymptotic across all cell types was chosen. Results shown herein were obtained using a propagation number of 3. Transition probabilities were calculated using 200 nearest neighbors and a sampling fraction of 0.5 and were used to derive cell state transition vectors on a per-cell basis. The corresponding vector field was obtained by averaging single-cell transition vectors across a grid superimposed on the input *t*SNE with a cell density parameter (`min_mass`) of 2.4. Perturbation scores (PS) were calculated by taking the inner product of the simulated transition vectors and vectors representing unperturbed development, which were defined as the gradient of the previously calculated pseudotime. For transferring pseudotime values onto the preexisting grid, both kNN and polynomial regression were tested across a range of parameter values (kNN: 30-1000 nearest neighbors, polynomial: degree 1-5). Results obtained using kNN regression with 200 nearest neighbors are included in this study. Vector fields were visualized using built-in wrapper functions implemented with matplotlib (v3.6.3). Results for cell state transition vectors and PS were benchmarked against those obtained using randomly generated regression coefficients.

#### Identification of lineage-promoting TFs

To identify TFs that putatively govern cell fate acquisition, heterozygous LOF was simulated as described above for all 363 TFs included in the filtered LGE dataset. Negative and positive perturbation scores, corresponding to cell fate stabilization and destabilization, respectively, were summed over digitized pseudotime bins that overlapped with cell types of interest (BPs: bin 4; D1-MSNs: bins 6 and 7). TFs were ranked by the magnitude of their PS sums as a measure of their predicted regulatory capacity.

#### Estimation of cell type abundances following TCF4 network perturbation

The effect of *TCF4* perturbation on the fate specification of individual cells was modeled with discrete-time Markov chain Monte Carlo simulations using 10 chains of length 2000 each. The initial state space was defined by the distribution of LGE cells delineated by snRNAseq. Simulations were run using either a random transition matrix or the transition matrix generated from *in silico TCF4* LOF. No burn-in period was defined; however, including 2000 steps in each chain enabled sufficiently long random walks for cells to converge to steady states with high transition probabilities, which is the intention of burn-in. For quantifying MSN subtype specification, results were filtered to contain only cells that began the simulation as pre-MSNs (*n*=598). Terminal cell identity was assigned by collapsing final states for a given starting cell into the most frequent state across 10 Markov chains. Specification frequencies for each MSN subtype were calculated (as a proportion of initial pre-MSNs) and embedded into network graphs constructed using the `qgraph` package (v1.9.8) in R.

#### Cell type conservation analysis

To correlate progenitor-specific transcriptomic signatures across species, marker genes for progenitor cells in the mouse striatum were identified using the `FindAllMarkers` function in Seurat following log-normalization of raw counts using the `NormalizeData` function. Marker genes were identified using a Wilcoxon rank-sum test with stringent thresholds for differential expression (`logfc.threshold=1`) and percentage of cells expressing a given gene (`min.pct=0.25`). Genes were concatenated across cell types, and redundant markers (*i*.*e*., genes identified in more than one cell type) were excluded, leaving 322 genes for conservation analysis. IDs for human homologs of non-redundant markers were obtained from The Jackson Laboratory. *t*-statistics for each marker were calculated for each cell type, as previously described^168^, using the following formula:

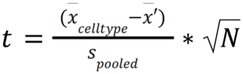

where 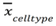 is the mean expression of a given gene in an individual cell type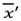, is its mean expression across all other cell types, *N* is the cluster size for the cell type of interest, and is the 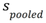 pooled sample standard deviation, calculated according to:

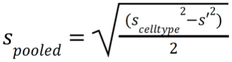

Species-specific *t*-statistics were merged into a single data frame, and the Pearson correlation coefficients between cell types were calculated using the `cor` function in R. Correlations were visualized as a heatmap using `pheatmap` (v1.0.12) in R.

### RNA *in situ* hybridization in developing mouse striatum

RNA *in situ* hybridization images for *Tcf4, Gsx2, Ascl1, Dlx1*, and *Dlx2* were obtained from the Allen Developing Mouse Brain Atlas (https://developingmouse.brain-map.org/). Representative coronal and sagittal sections containing the medial and lateral ganglionic eminences or striatum were included from E11.5, E13.5, E15.5, E18.5, and P14. Embryonic ages were selected to correspond to important stages of MSN development, including AP-dominated neurogenesis (E11.5)^16^, establishment of the SVZ (E13.5)^169^, BP-dominated neurogenesis (E15.5)^16^, and intermixing and functional segregation of D1- and D2-MSN subtypes (E18.5)^170,171^.

### Quantitative reverse transcription polymerase chain reaction (qRT-PCR)

Following RNA extraction using the RNeasy Mini Kit, 400 ng of total RNA was reverse-transcribed using iScript Reverse Transcription Supermix (Bio-Rad, cat. # 1708841) according to the manufacturer’s instructions. cDNA was PCR-amplified using SsoAdvanced Universal SYBR Green Supermix (Bio-Rad, cat. # 1725274) according to the following thermal profile: 95°C for 3 min, 40 cycles of 95°C for 10 s, 58°C for 30 s. Target gene expression was detected using a CFX96 Optical Reaction Module (Bio-Rad, cat. # 1845097) appended to a C1000 Touch Thermal Cycler Chassis (Bio-Rad, cat. # 1841100). CFX Maestro Software (Bio-Rad) was used to obtain Ct values and examine melt curves to assess target amplicon fidelity and specificity. Changes in gene expression were determined using the ΔΔCt method, with Ct values for genes of interest normalized to a *Gapdh* (mouse) or *RPL13A* (human) internal reference. A list of primer sequences is provided in Table S5.

### Single-molecule RNA fluorescence *in situ* hybridization (smRNA-FISH)

Human MSN-like neurons were differentiated as described above from NPCs stably expressing dCas9-KRAB-MeCP2 and CRISPR sgRNAs. Mouse brains were removed from −80°C storage, equilibrated to −20°C for 1-2 h, and cut into 10-μm coronal sections using a Thermo Fisher HM525NX cryostat and mounted onto Fisherbrand Superfrost Plus Microscope Slides (Fisher Scientific, cat. # 12-550-15). Sections were air-dried on dry ice for at least 1 h and stored at −80°C. Target gene expression was detected using the RNAscope Multiplex Fluorescent v2 Assay (Advanced Cell Diagnostics (ACD), cat. # 323110)^172^ according to the manufacturer’s instructions, with slight modification. Briefly, cells or tissue were fixed in ice-cold 10% neutral-buffered formalin (Fisher Scientific, cat. # 22-046-361) for 15 minutes and serially dehydrated by passage through an ethanol gradient. Endogenous peroxidase activity was blocked using hydrogen peroxide (ACD, cat. # 322330), and permeabilization and RNA unmasking were accomplished using Protease IV (ACD, cat. # 322340). Probes were hybridized at 40°C for 2 h and stored overnight in 5× saline-sodium citrate (SSC). Probe combinations included:

#### Progenitor subtype quantification (mouse)

*Ascl1*-C2 (ACD, cat. # 313291-C2) and *Dlx2*-C3 (ACD, cat. # 555951-C3) diluted 1:50 in *Dcx*-C1 (ACD, cat. # 478671)

#### MSN subtype quantification (mouse)

*Drd2*-C2 (ACD, cat. # 406501-C2) and *Drd1*-C3 (ACD, cat. # 461901-C3) diluted 1:50 in *Ppp1r1b*-C1 (ACD, cat. # 405901)

#### MSN subtype quantification (human)

*DRD2*-C2 (ACD, cat. # 553991-C2) and *DRD1*-C3 (ACD, cat. # 524991-C3) diluted 1:50 in *PPP1R1B*-C1 (ACD, cat. # 477021)

The following day, probes were fluorescently labeled using Opal dyes (Akoya Biosciences) diluted (1:750) in TSA Buffer (ACD, cat. # 322810). Targets were matched with Opal dyes according to anticipated channel background and gene expression level (520 nm (green): high expressors, 570 nm (red) and 690 nm (far-red): low expressors). All samples were counterstained with DAPI (ACD, cat. #320858) prior to coverslip mounting using Prolong Glass Antifade Mountant (Thermo Fisher Scientific, cat. # P36984). Samples were imaged using a Keyence BZ-X800 microscope with OP-87767 filter cubes for GFP, Texas Red PE, Cy5, and DAPI. Cultured cells were imaged at 40× (PlanFluor NA 0.60) magnification. Tissue sections were imaged at 40× (PlanApo NA 0.95) and 100× (PlanApo NA 1.45 with oil immersion) magnifications. Image stitches were created using the BZ-X800 Analyzer software.

### smRNA-FISH image analysis

All quantitative analyses were performed on unprocessed images. Maximum and average SVZ width were quantified in ImageJ (v2.14). Maximum SVZ width was determined by measuring the shortest linear distance between the LV apical surface and the furthest point lying on the lateral border of the region demarcated by *Ascl1*/*Dlx2* double positivity. Average SVZ width was determined by tracing the perimeter of this *Ascl1*^*+*^/*Dlx2*^*+*^ region, calculating the circumscribed area, and scaling this area by the length of the LV-SVZ interface. To quantify cell type abundances, stitched images were analyzed in QuPath (v0.4.3)^173^. For each image, individual channels were overlaid using Nikon NIS-Elements software, and the resulting composite images were converted to Nikon (.nd2) files, which can be opened in QuPath. DAPI^+^ regions of interest (ROIs) were selected using the “Cell detection” functionality. Nuclear detection and segmentation were optimized by increasing the background radius, decreasing Gaussian smoothing (sigma), and lowering the intensity detection threshold. These settings were then applied to every image within a given experiment. Subnuclear puncta for individual markers were detected with the “Subcellular detection” functionality using empirically determined detection thresholds that were held constant across images within an experiment. Detection was split by intensity and shape, and smoothing was applied before detection. Clusters were included in detection measurements. Cell type abundances were tabulated in R by counting the number of ROIs that were positive for each marker. For cultured MSN-like neurons, MSNs were defined as being *PPP1R1B*^*+*^ and either *DRD1*^*+*^ or *DRD2*^*+*^. For mouse brain sections, striosome MSNs were defined as being *Ppp1r1b*^*+*^, and matrix MSNs were defined as being *Ppp1r1b*^*-*74,87^. Double-DAR-positive (*Drd1*^*+*^/*Drd2*^*+*^) cells were observed both *in vitro* and *in vivo* but were excluded from quantitative analysis. Representative images underwent pseudocoloring and brightness and contrast adjustment in ImageJ. Within a given experiment, brightness and contrast thresholds for each channel were set as the averaged auto-threshold value across all images.

### Immunocytochemistry (ICC)

At the indicated time points, human NPC derivatives were fixed in ice-cold methanol for 10 min at −20°C, blocked at room temperature for 1 h in 1% bovine serum albumin (BSA; Thermo Fisher Scientific, cat. # 37525) and 5% goat serum (Thermo Fisher Scientific, cat. # 16210064) dissolved in PBS containing 0.1% Tween-20 (Fisher Scientific, cat. # BP337), and incubated at 4°C overnight with primary antibodies diluted in 1% BSA/5% goat serum at the dilutions listed in Table S7. The following day, cells were washed 3 times in PBS and incubated in the dark with fluorophore-conjugated secondary antibodies (see Table S7) for 1 h at room temperature. Cells were again washed in PBS before counterstaining and mounting overnight in the dark using ProLong Diamond Antifade Mountant with DAPI (Thermo Scientific, cat. # P36962). Images were captured using a Keyence BZ-X800 microscope with a 40× objective.

### ICC image analysis

Colocalization analysis was performed using the JACoP plugin (v2.0)^174^ for ImageJ. Single-channel images were first segmented to filter background and enhance nuclei, which were distinguished from DAPI^+^ microinclusions using minimum size (>0.01 in^2^) and circularity (>0.1) criteria. Colocalization was determined using an object-based method in which TF staining was first refined using an empirically determined threshold equal to the minimum fluorescence intensity for which individual nuclei were resolvable over background across all images, and overlap frequency was calculated between refined TF signal and the centroid (*i*.*e*., geometric center) of each DAPI^+^ ROI. For quantifying double-positive (*e*.*g*., ASCL1/DLX2, MEIS2/ISL1) nuclei, this process was performed iteratively by: (1) creating masks for singly-positive nuclei as described above, and (2) using these masks to define ROIs for a second marker. Overlap frequency was tabulated using the intensity-weighted centroid (*i*.*e*., center of mass) of each singly-positive ROI to minimize bias from geometric distortions introduced during the first round of masking. Representative images underwent pseudocoloring and brightness and contrast adjustment as described above. Background was reduced in all representative images using the rolling ball algorithm in ImageJ (radius = 30-50 pixels).

### Immunoblotting

Human NPCs were suspended in radioimmunoprecipitation assay (RIPA) lysis buffer [50 mM Tris-HCl (pH 7.4), 150 mM NaCl, 6 mM sodium deoxycholate, 1.0% NP-40, 0.1% sodium dodecyl sulfate (SDS)] supplemented with Halt Protease Inhibitor Cocktail (1×) (Thermo Fisher Scientific, cat. # 78438) and EDTA (5 mM). Lysates were sonicated at 4°C using a Bioruptor Pico (Diagenode, cat. # B01060010) according to the manufacturer’s instructions for cultured cells. Lysates were cleared by centrifugation, quantified using the BCA Protein Assay (Thermo Fisher Scientific, cat. # 23227), and subjected to immunoblot analysis, as described previously^51^. Briefly, 10-25 μg of total protein was separated on 4-15% Mini-PROTEAN TGX Precast Gels (Bio-Rad, cat. # 4561083EDU) run in 1× Tris/Glycine Buffer (Bio-Rad, cat. # 1610771EDU) containing 0.1% SDS at 150 V for 45 min. Separated proteins were transferred to Immun-Blot PVDF membranes (Bio-Rad, cat. # 1620177) in 1× Tris/Glycine Buffer containing 20% methanol at 90 V for 70 min. Membranes were blocked in Intercept Blocking Buffer (LI-COR Biosciences, cat. # 927-70001) for 1 h at room temperature and incubated with primary antibodies against TCF4 (Santa Cruz Biotechnology, cat. # sc-393407) (see^99^ for validation) and β-actin (Thermo Fisher Scientific, cat. # MA5-33078) in Intercept Blocking Buffer containing 0.1% Tween-20 overnight at 4°C with continuous rocking. The next day, membranes were washed three times in PBS containing 0.1% Tween-20 (PBS-T) and incubated with IRDye 680RD Goat anti-Mouse IgG (LI-COR, cat. # 925-68070) and 800CW Goat anti-Rabbit IgG secondary antibodies (LI-COR, cat. # 925-32211) at room temperature for 1 h. Membranes were washed three times in PBS-T, visualized using the LI-COR Odyssey fluorescence imaging system, and quantified using the gel analysis tool in ImageJ. Fluorescence intensity curves were derived by drawing isometric boxes around full-length TCF4 (TCF4-B) and β-actin bands. Area under the intensity curve for TCF4-B was normalized to β-actin in the same lane to control for differences in protein loading. Antibody dilutions are provided in Table S7.

### Proliferation assay

NPC proliferation was quantified by visualizing incorporation of 5-ethynyl-2’-deoxyuridine (EdU) into nascent DNA using the Click-iT EdU Imaging Kit (Thermo Fisher Scientific, cat. # C10086) according to the manufacturer’s instructions. Cells stably expressing *lacZ* and *TCF4* CRISPRi constructs were seeded onto laminin-coated 12-well culture plates (60,000 cells/well). At DIV4, cells were assayed for EdU incorporation for 1 h. As a negative control, a subset of wells was pre-treated with cytarabine (cytosine β-D-arabinofuranoside; 50 μM) (Tocris Bioscience, cat. # 4520) for 6 h to induce cell cycle arrest. Cells were fixed in 10% neutral buffered formalin and permeabilized with 0.5% Triton X-100 prior to fluorescent labeling of EdU with an Alexa Fluor 488 azide. EdU incorporation was visualized with a Keyence BZ-X800 microscope using a 20× (PlanFluor NA 0.75) or 40× objective and quantified as EdU^+^ nuclei as a percentage of total nuclei using the JACoP plugin for ImageJ.

### Statistical analysis

With the exception of RNAseq data, which were analyzed and visualized in R or Python, statistical analysis and data visualization were carried out in GraphPad Prism (v9). Unless otherwise indicated, data are depicted as mean ± SEM, with all data points superimposed on summary statistics. For all comparisons, α = 0.05 was used as the threshold for statistical significance. Where mean was used as a measure of central tendency, significance was determined using a two-sided Mann-Whitney *U* test for categorically univariate comparisons or two-way analysis of variance (ANOVA) for categorically bivariate comparisons. For ANOVA, multiple comparisons were corrected *post hoc* using the Holm-šídák method. Assumptions for ANOVA (normality of residuals, homoscedasticity) were checked for each dataset. MSN subtype abundances from RNAscope analyses were compared by constructing Poisson generalized linear models (GLMs) using the `glm` function in R. D1-MSN counts were assigned as a response variable, and sex (*ex vivo*), cell culture well (*in vitro*), and genotype (*in vitro* and *ex vivo*) were assigned as predictor variables. Models were offset by `log(total MSN counts)` in each sample to account for differences in sample size. Significance values were calculated by performing a Wald test against the null hypothesis that the genotype regression coefficient (`β`_*genotype*_) in each model was 0. Results in Figure S2, S8, and S9 also used a two-sided Welch’s t-test.

## Data and code availability

Bulk RNAseq data generated in this study have been deposited in the Gene Expression Omnibus (GEO) under accession number GSE352936. snRNAseq data from human striatal organoids were previously deposited in GEO under accession number GSE183903. snRNAseq data from human fetal LGE were previously deposited in the ArrayExpress database at EMBL-EBI (www.ebi.ac.uk/arrayexpress/) under accession number E-MTAB-8894. snRNAseq data from mouse striatum are available through the UCSC Cell Browser (https://cells.ucsc.edu/?ds=mouse-striatal-dev). Custom R and Python code from this study is available upon request. All materials and data that support the findings of this study are available upon request to the corresponding author.

## ACKNOWLEDGEMENTS

Schematics in Figures 2, 3, 7, and S9 were created with BioRender. We thank all members of the Day Lab for their support and critical assessment of this work. We thank Ashwinikumar Kulkarni and Gena Konopka (University of Texas Southwestern Medical Center), Dan Zhang and Zhiheng Xu (Chinese Academy of Sciences), and Vittoria Bocchi and Elena Cattaneo (University of Milan) for the provision of processed single-cell RNA sequencing data. We are grateful to all cell and tissue donors for their generosity. For RNA sequencing and quality control, we acknowledge the UAB Heflin Center for Genomic Sciences, which is supported by an NIH Shared Instrumentation Grant (S10OD032422). We acknowledge support from the University of Alabama at Birmingham Biological Data Science Core, RRID:SCR_021766. This work was supported by NIH grants T32HG008961 (N.J.R.), R01DA054714 (J.J.D.), R01NS131615 and R01NS129914 (B.D.P.), and an Emerging Scholar Award from the Civitan International Research Center (N.J.R.).

## AUTHOR CONTRIBUTIONS

Conceptualization: N.J.R. and J.J.D.; Methodology: N.J.R., B.D.P., and J.J.D.; Investigation: N.J.R. and J.J.T.; Formal analysis: N.J.R.; Data curation: N.J.R. and J.J.D.; Visualization: N.J.R.; Resources: L.M.J. and B.D.P.; Software: L.I.; Writing (original draft): N.J.R.; Writing (review and editing): all authors; Supervision: J.J.D.; Funding acquisition: N.J.R. and J.J.D.

---

**Figure S1.**
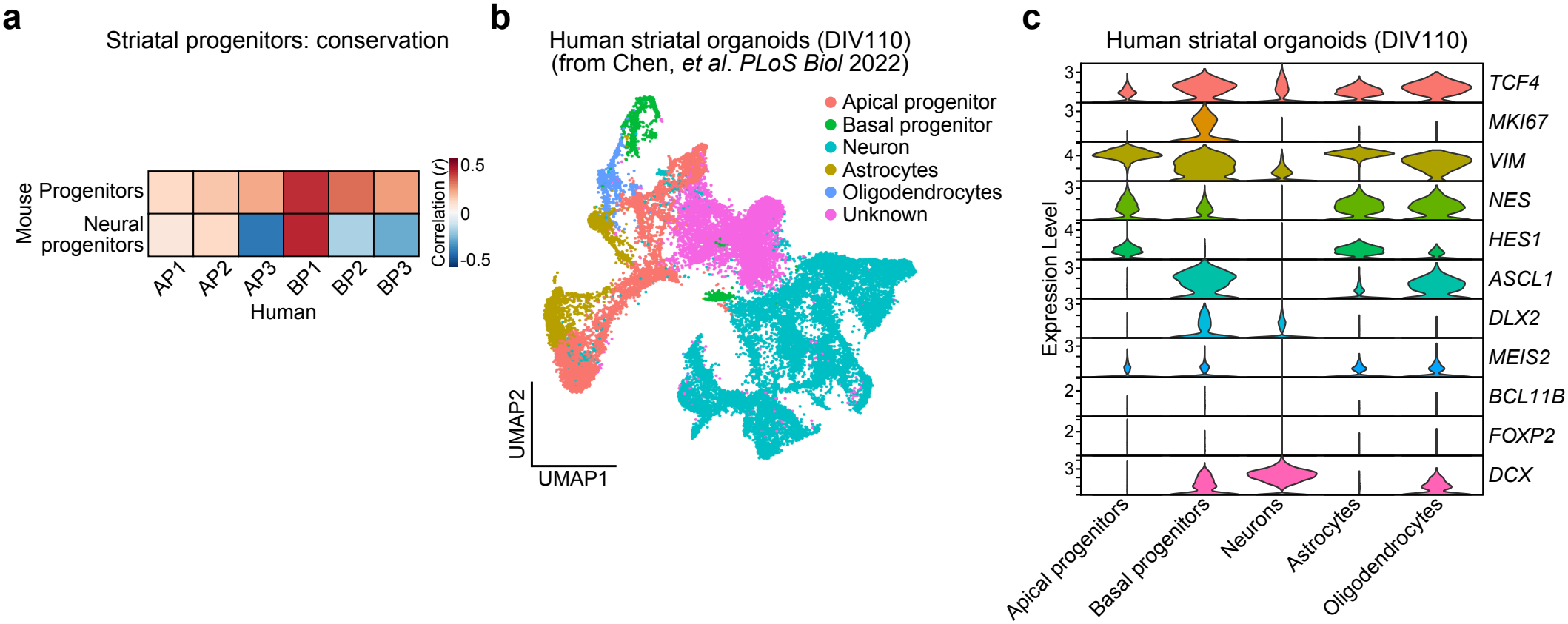
Striatal progenitors share conserved molecular features across rodents and humans. **a**, Heatmap depicting transcriptomic similarity between progenitor populations from mouse striatum (rows) and human LGE (columns). Transcriptomic similarity serves as a measure of conservation between cell types and is quantified by correlating (Pearson’s *r*) expression of progenitor-specific marker genes between species. Human APs and BPs are positively correlated with murine progenitors, with BPs exhibiting a stronger correlation indicative of greater conservation. Correlation between human progenitors and murine neural progenitors is inconsistent across progenitor subtypes, likely reflecting the mixed nature of this population in mice. **b**, UMAP embedding of snRNAseq data from human striatal organoids after 110 days *in vitro* (DIV). Major NPC lineages (neurons, astrocytes, oligodendrocytes) are present, as are both apical and basal progenitors. **c**, Violin plot showing expression of *TCF4* and markers of stem, progenitor, and neuronal populations in striatal organoids shown in (b). As in the mouse striatum and human LGE, *TCF4* is most highly expressed in BPs, which are marked by *ASCL1* and *DLX2* as well as the proliferation marker *MKI67*. Neurons exhibit moderate *TCF4* expression concomitant with high expression of the immature neuronal marker *DCX* and minimal expression of the MSN TFs *MEIS2* and *BCL11B*, suggesting these cells are not fully mature and may resemble the pre-MSN state observed *in vivo*.

**Figure S2.**
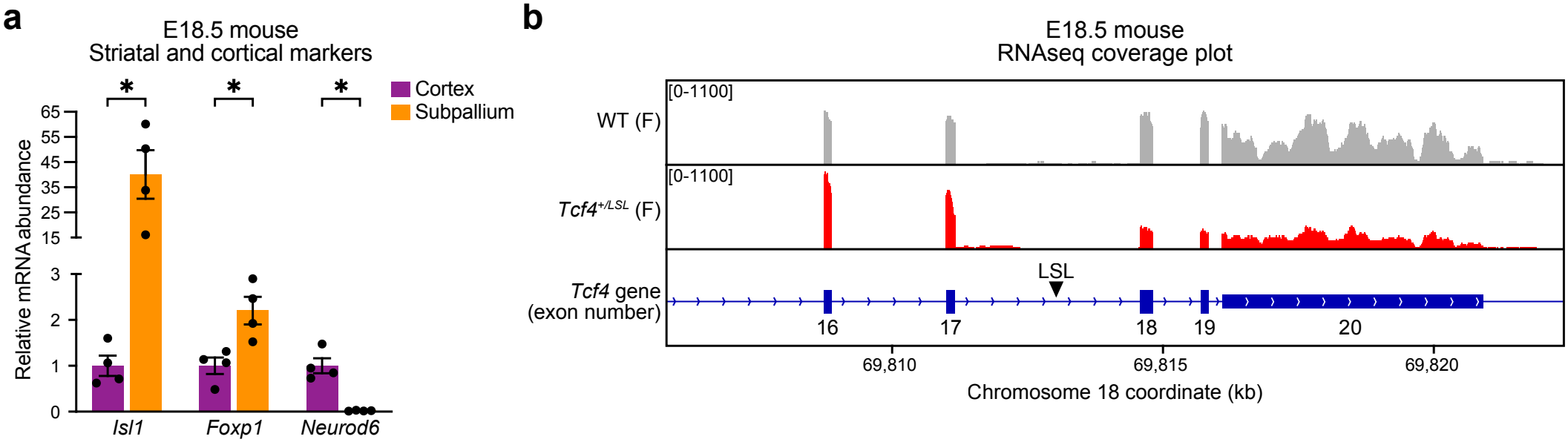
Validation of regional and genetic identity for E18.5 mouse RNA sequencing. **a**, qRT-PCR measuring striatal (*Isl1, Foxp1*) and cortical (*Neurod6*) marker expression in tissue collected from WT and *Tcf4*^*+/LSL*^ mice. Microdissected cortex (purple) is included as a comparison group to show specificity of regional marker expression. *n*=4 (2M/2F) per region. **b**, Representative coverage plots from WT (gray) and *Tcf4*^*+/LSL*^ (red) samples showing density of RNAseq reads mapped to the indicated exons of *Tcf4*. Scale (top left of each track) indicates read count. Insertion site of the *lox-STOP-lox* (LSL) cassette is indicated. LSL insertion is known to reduce transcription of downstream regions (in this case, exons 18-20). Thus, *Tcf4*^*+/LSL*^ samples are expected to have fewer (~50% of WT) reads mapping to these exons, as shown. In (a), \**p* < 0.05, two-sided Welch’s *t* test with Holm-šídák correction.

**Figure S3.**
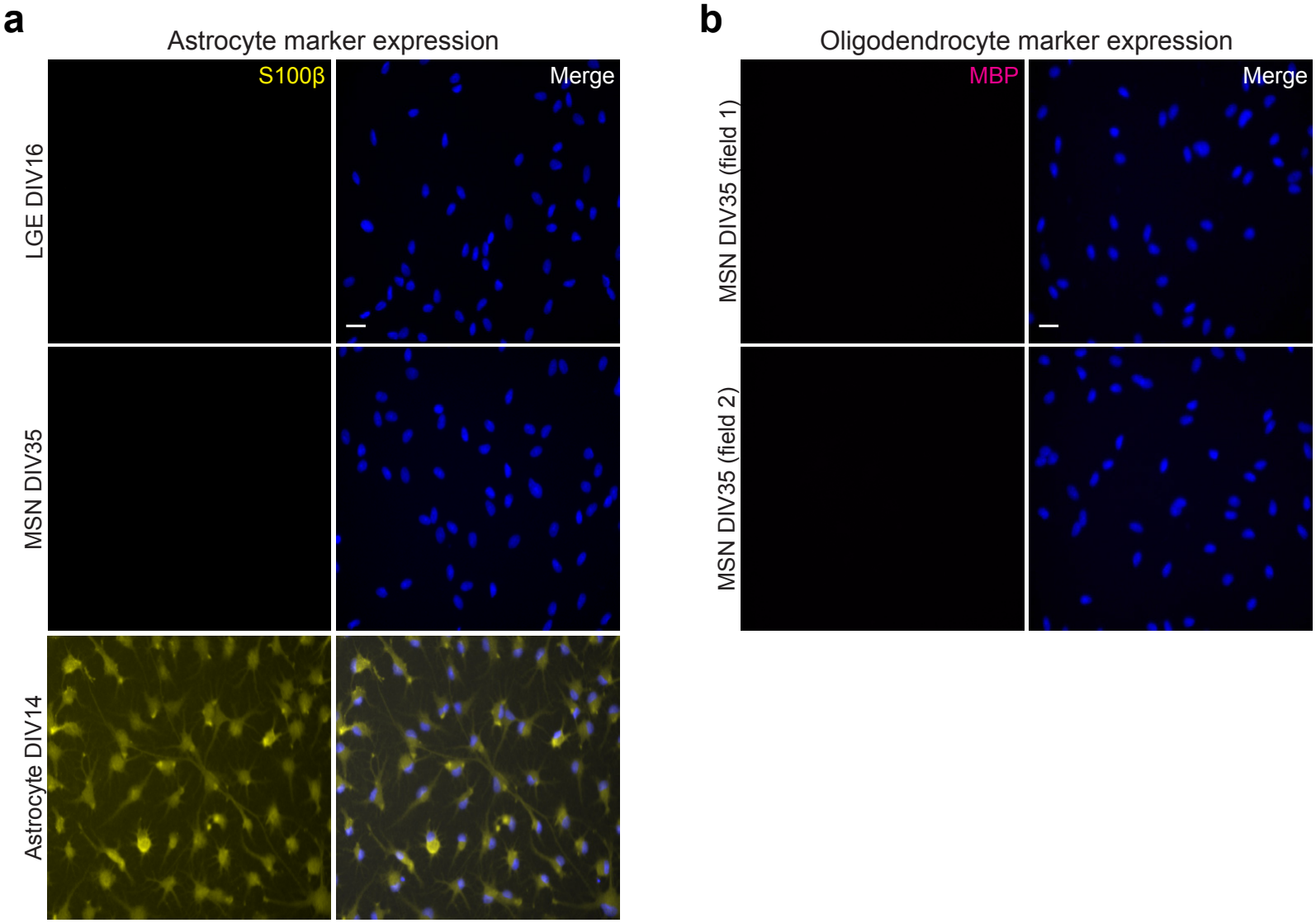
*In vitro* MSN differentiation produces minimal glial contamination. **a**, Representative images showing astrocyte marker (S100β) expression in human NPC-derived LGE progenitor and MSN cultures at the indicated time points. Astrocytes differentiated *in vitro* from the same NPC line are included as an S100β^+^ reference. Scale bar: 25 μm. **b**, Representative images showing oligodendrocyte marker (myelin basic protein; MBP) expression in human NPC-derived MSN cultures across two visual fields. The absence of astrocyte and oligodendrocyte marker expression confirms the specificity of our protocol for the neuronal lineage. Scale bar: 25 μm.

**Figure S4.**
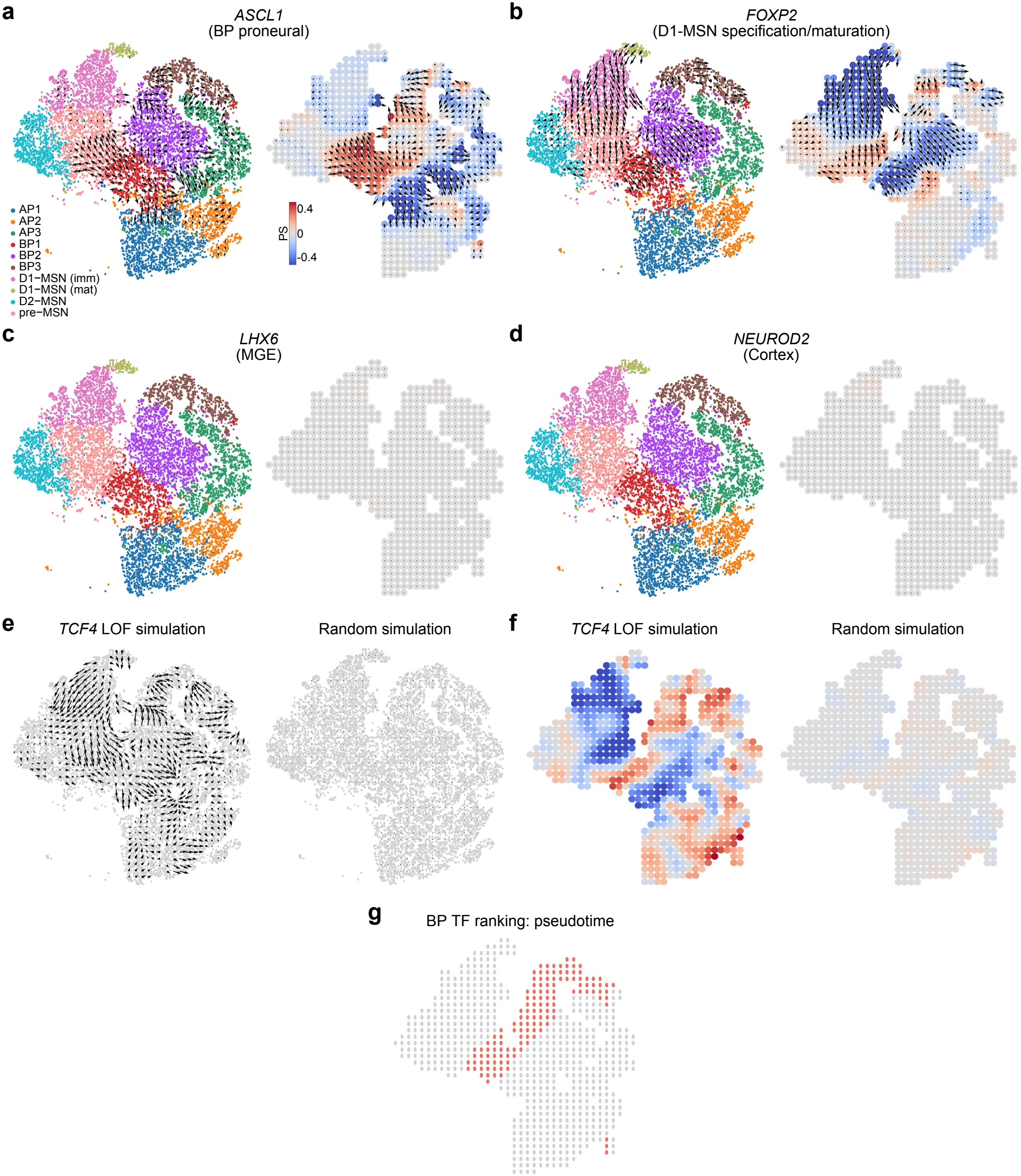
*In silico* TF perturbation accurately reconstructs cell type- and region-specific developmental dysfunction. **a and b**, Simulated developmental trajectories (left) and corresponding perturbation scores (right) following *in silico* heterozygous LOF of the BP proneural TF *ASCL1* (a) or D1-MSN-specifying TF *FOXP2* (b). A positive PS (red) indicates convergence on a particular cell state, while a negative PS (blue) indicates divergence from a cell state. Loss of *ASCL1* stabilizes the BP state, consistent with previous observations that *ASCL1* LOF reduces BP neuronal differentiation. Loss of *FOXP2* diverts developmental trajectories from the D1-MSN lineage, in line with existing experimental evidence and similar to our observation with *TCF4* LOF. **c and d**, Simulated developmental trajectories (left) and corresponding perturbation scores (right) following *in silico* heterozygous LOF of the MGE lineage-defining TF *LHX6* (c) or cortical developmental master regulator *NEUROD2* (d). As expected, LOF of these TFs predicts no effect on LGE development. **e and f**, Developmental trajectories (e) and perturbation scores (f) following *in silico TCF4* heterozygous LOF (left) or simulation using random transition probabilities (right), illustrating specificity of *TCF4* LOF for predicting cell fate transitions. **g**, Digitized pseudotime grid highlighting pseudotime bin (bin 4) used for BP TF ranking.

**Figure S5.**
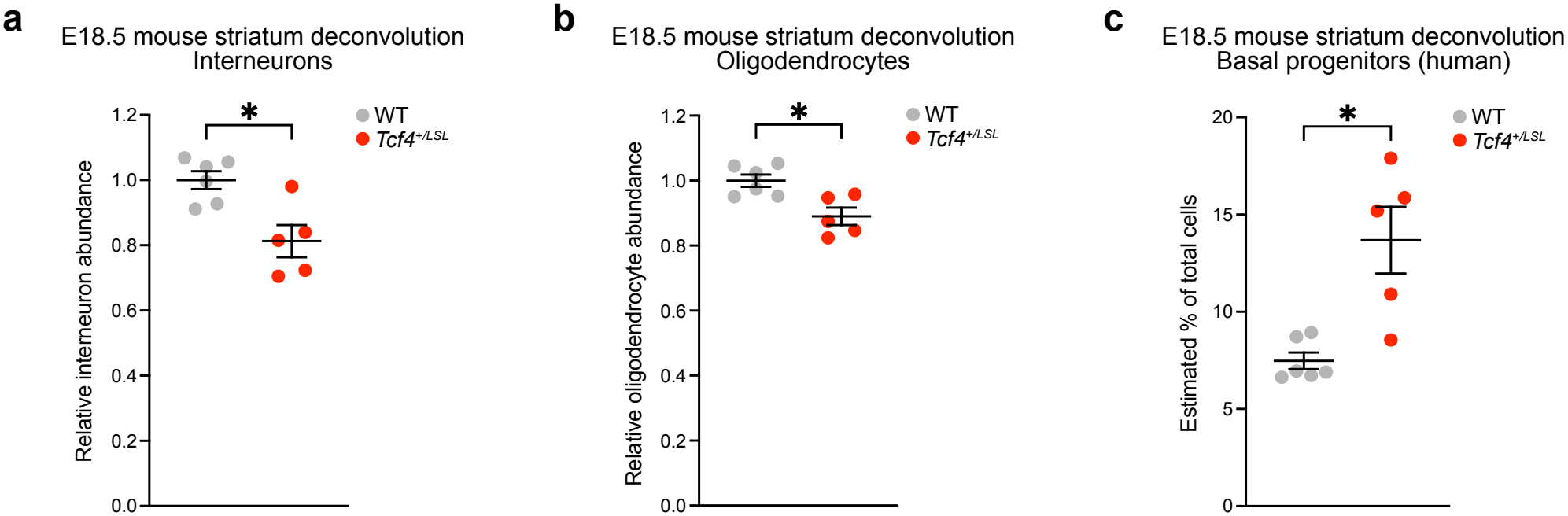
Cellular deconvolution captures *Tcf4*-dependent cell type alterations in the developing striatum. **a and b**, Cellular deconvolution of striatal bulk RNAseq from E18.5 WT and *Tcf4*^*+/LSL*^ mice using a murine striatal single-cell reference predicts a decrease in interneurons (a) and mature oligodendrocytes (b) *in vivo* with *Tcf4* heterozygous LOF, consistent with previous observations in *Tcf4* LOF models. **c**, Bulk RNAseq deconvolution using a human striatal organoid single-cell reference predicts an increase in basal progenitors in *Tcf4*^*+/LSL*^ mice, suggesting potential conservation of the progenitor expansion phenotype. In (a)-(c), *n*=6 (3M/3F) for WT, 5 (2M/3F) for *Tcf4*^*+/LSL*^. \**p* < 0.05, two-sided Mann-Whitney *U* test.

**Figure S6.**
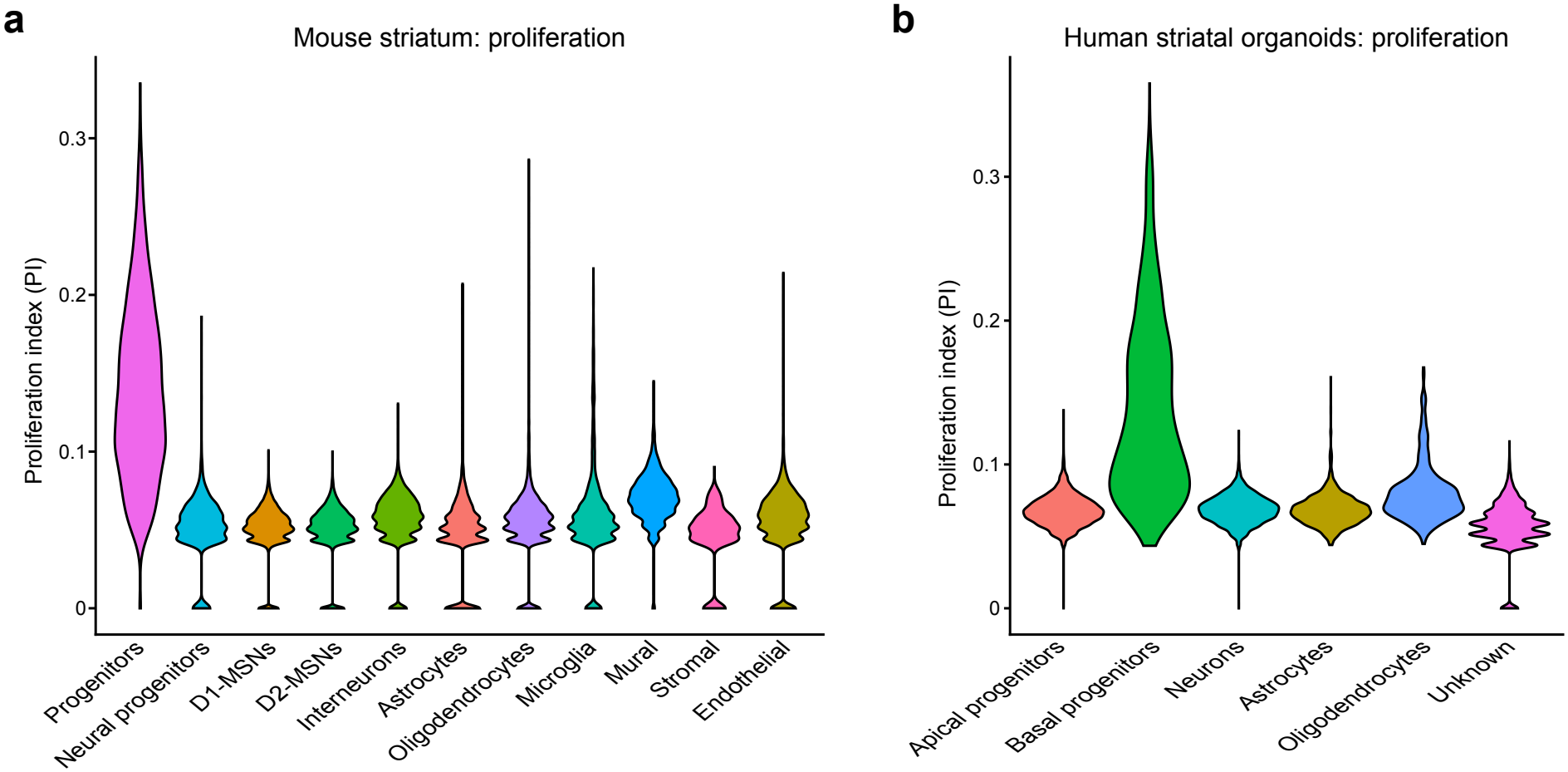
Basal progenitors are highly proliferative in the murine developing striatum and human striatal organoids. **a-b**, Violin plots showing cell type-specific proliferation index (PI) values in mouse striatum (a) and human striatal organoids (b). Similar to human LGE, BPs and BP-like cells (“Progenitors”) have the highest proliferation indices, asserting high proliferation as a conserved property that defines this cell type.

**Figure S7.**
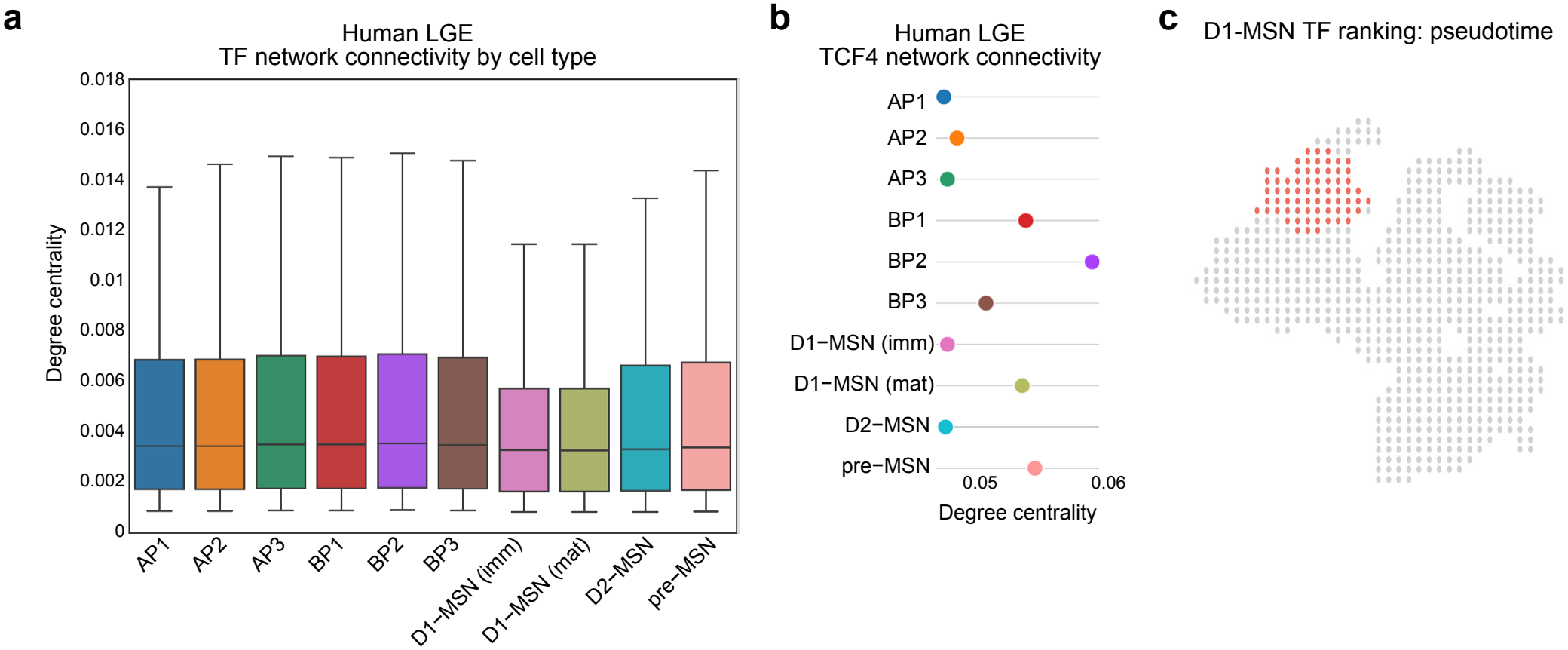
TCF4 exhibits high predicted regulatory activity in D1-MSNs. **a**, Box-and-whisker plot depicting cell type-specific TF connectivity across all TFs expressed in the human LGE. Connectivity is quantified by degree centrality, which is a measure of the number of edges (*i*.*e*., target genes) connected to a node (*i*.*e*., TF). Lines represent median centrality values. Boxes and whiskers represent interquartile range (IQR) and ±1.5×IQR, respectively. Cell types do not show global differences in TF connectivity, enabling comparisons of individual TFs between cell types that are not confounded by cell type-intrinsic differences in GRN structure. **b**, Dot plot illustrating TCF4 connectivity by cell type in the human LGE. Higher connectivity suggests stronger TCF4 regulatory activity in specific cell types (D1-MSNs, BPs, and pre-MSNs). **c**, Digitized pseudotime grid highlighting pseudotime bins (bins 6 and 7) used for D1-MSN TF ranking.

**Figure S8.**
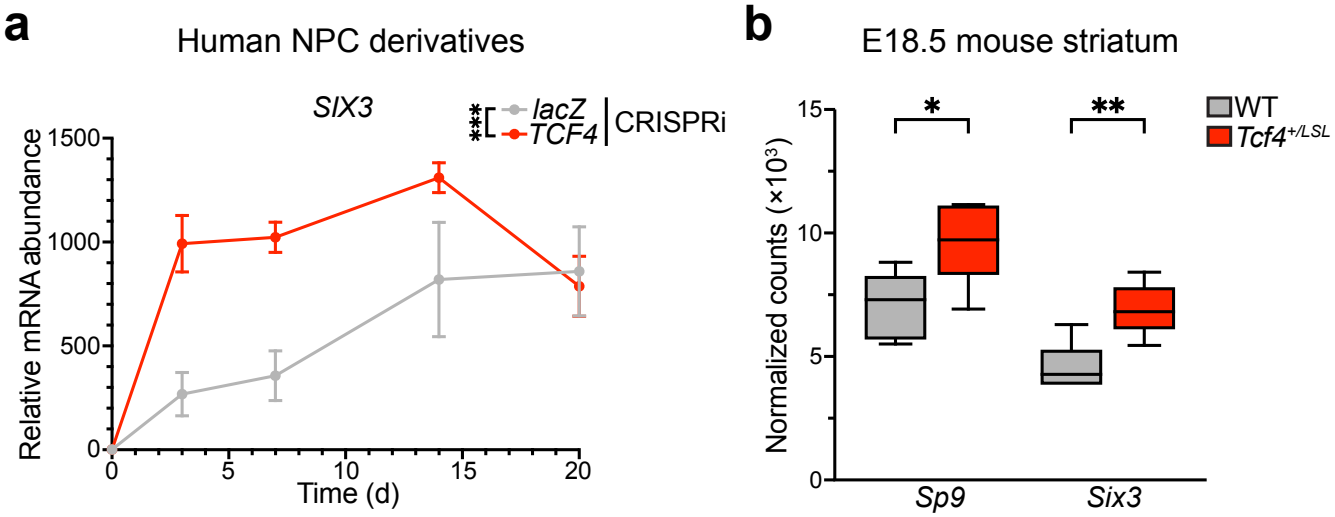
TCF4 LOF induces expression of TFs that define the D2-MSN lineage. **a**, Longitudinal qRT-PCR of *SIX3* expression during *in vitro* differentiation of human NPCs transduced with the indicated CRISPRi constructs. Following *TCF4* depletion, the D2-defining TF *SIX3* is markedly upregulated during initial BP morphogenesis and throughout BP maintenance compared to *lacZ* control. *n*=4 (DIV0), *n*=8 (all other time points) per genotype. **b**, Box-and-whisker plot depicting normalized counts values for the D2-defining TFs *Six3* and *Sp9* in the striatum of E18.5 WT and *Tcf4*^*+/LSL*^ mice. Lines represent median counts values. Boxes and whiskers represent interquartile range and total range (*i*.*e*., minimum and maximum counts values), respectively. Similar to *in vitro*-derived human striatal progenitors, D2-defining TF expression is elevated by TCF4 LOF *in vivo. n*=6 (3M/3F) for WT, 5 (2M/3F) for *Tcf4*^*+/LSL*^. \**p* < 0.05, \*\**p* < 0.01, two-way ANOVA with Holm-šídák correction (a) or two-sided Welch’s *t* test with Holm-šídák correction (b).

**Figure S9.**
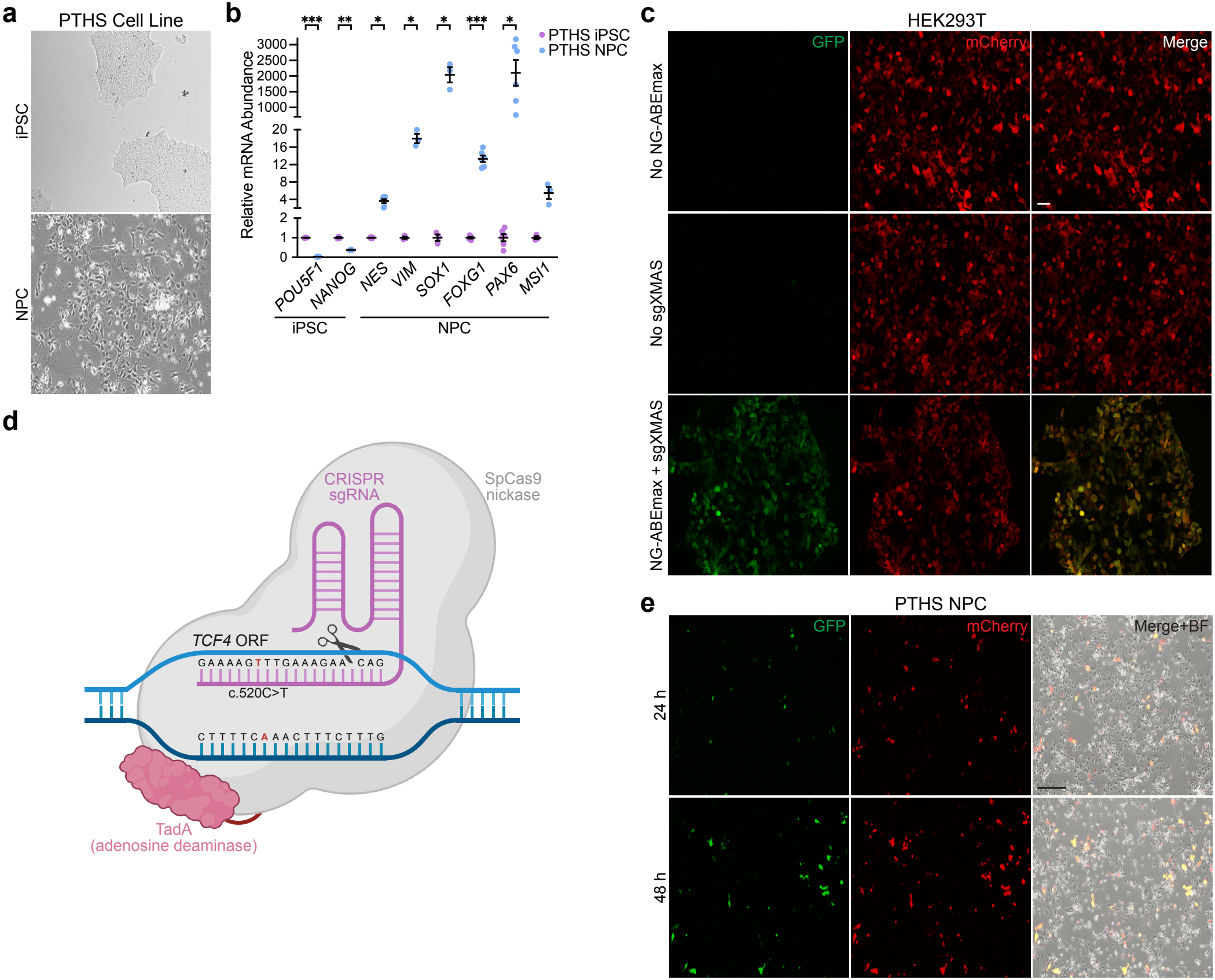
Validation of iPSC neural induction and base editing enrichment. **a**, Representative images of iPSC colonies (top) and their dissociated NPC derivatives (bottom) following neural induction. iPSC colonies have smooth borders and contain small, rounded cells, while NPCs exhibit characteristic flattened, branched morphology. **b**, qRT-PCR showing neural induction-associated downregulation of iPSC markers (*POU5F1* (encoding OCT4) and *NANOG*) and upregulation of NPC markers (genes encoding Nestin, Vimentin, SOX1, FOXG1, PAX6, and Musashi1). **c**, Representative images of HEK293T cells transfected with pEF-XMAS-1xSTOP plus the indicated constructs expressing the XMAS-TREE CRISPR RNA (sgXMAS) or near-PAMless adenine base editor (NG-ABEmax). Read-through expression of GFP (*via* editing of the STOP codon separating mCherry and GFP ORFs) is possible only when all components of the XMAS-TREE system are present, confirming specificity using a PAM-expanded Cas9 variant. Scale bar: 50 μm. **d**, Schematic illustration of base editing strategy to correct a *TCF4* pathogenic mutation in PTHS patient-derived NPCs. The editing enzyme consists of a TadA adenosine deaminase domain (pink) appended to *Streptococcus pyogenes* (Sp) Cas9 nickase (gray). The single guide RNA (sgRNA; purple) directs the enzyme to the mutation site (c.520C>T; bold red, light blue strand) in the *TCF4* open reading frame. Mutagenesis causes replacement of the antisense residue with adenosine (bold red, dark blue strand), which serves as the target site for editing. **e**, Representative images of PTHS NPCs transfected with XMAS-TREE constructs, including pDT-sgRNA-XMAS-1x containing the *TCF4* sgRNA depicted in (d). Images were taken 24 and 48 h post-transfection, as indicated. While transfection efficiency was low overall, a high proportion of mCherry^+^ cells (expressing pET-XMAS-1xSTOP) were also GFP^+^, indicating the presence of functional editing machinery. These GFP^+^/mCherry^+^ cells were subsequently selected and expanded for downstream analyses. Scale bar: 200 μm. In (b), \**p* < 0.05, \*\**p* < 0.01, \*\*\**p* < 0.001, two-sided Welch’s *t* test with Holm-šídák correction.

